# Nucleotide-State-Dependent Cholesterol Retention and Flip-Flop around Human ABCA1 in Coarse-Grained Simulations

**DOI:** 10.64898/2026.12.04.771398

**Authors:** Arvinpreet Kaur, Sukriti Sacher, Arjun Ray

**Affiliations:** Department of Computational Biology, Indraprastha Institute of Information Technology Delhi (IIIT-Delhi), Okhla Industrial Estate, Phase III, New Delhi 110020, India

## Abstract

ATP-binding cassette transporter A1 (ABCA1) initiates reverse cholesterol transport, but how its ATP-unbound and ATP-bound structures differ in their handling of membrane cholesterol is not known. We report 110 µs of coarse-grained molecular dynamics simulations (Martini 2): five 10 µs replicas per state of full-length human ABCA1 in the ATP-unbound (PDB 5XJY) and ATP/ Mg²⁺-bound (PDB 7TBW) conformations in a seven-component macrophage-like bilayer, and a 10 µs protein-free control. Near the protein, the frequency of cholesterol flip-flop depends on the state: in the 0.6 nm contact shell it is 0.40 times the bulk rate when ATP-unbound and 1.32 times when ATP-bound, while the duration of the midplane passage does not differ significantly. At the nine most persistently contacted residues of each state, the total time that a single cholesterol molecule spends in contact is about 1.8 times longer in the ATP-unbound state, and relative to the protein-free control cholesterol is not depleted from the contact shell in that state (1.22) but is slightly depleted when ATP-bound (0.91). Phosphatidylinositol is enriched 2.6- and 3.1-fold (ATP-unbound, ATP-bound) relative to the control, mainly through head-group contacts with basic residues. At the gateway at the base of the extracellular domains, phospholipids contact the protein and are raised above the bilayer in all five ATP-unbound replicas, whereas no ATP-bound replica shows gateway contact. The ensembles, held at their cryo-EM conformations by an elastic network, retain the distinct nucleotide-binding-domain separation and extracellular-domain tilt of the two structures. These results define state-dependent lipid environments around ABCA1 and identify residues for mutational tests.

## Introduction

Reverse cholesterol transport (RCT) removes excess cholesterol from peripheral cells and delivers it to the liver for excretion.[1,2] Cholesterol accumulation in macrophages drives atherosclerotic plaque formation, the pathological basis of cardiovascular disease, which causes approximately 17 million deaths annually worldwide.[3] The first and rate-limiting step of RCT is mediated by ATP-binding cassette transporter A1 (ABCA1), which effluxes free cholesterol and phospholipids onto lipid-free apolipoprotein A-I (ApoA-I) to form nascent HDL.[4,5] ABCA1 is also implicated in Tangier disease, Alzheimer’s disease, type II diabetes, and cancer drug resistance,[6,7] yet no compound that modulates ABCA1 activity has succeeded clinically,[8] underscoring the need for a mechanistic model of transporter function.

ABCA1 is a 2,261-residue member of the ABCA subfamily.[9] It comprises two transmembrane domains (TMD1 and TMD2, each of six helices), two nucleotide-binding domains (NBD1 and NBD2), two large extracellular domains (ECD1 and ECD2) that form an elongated hydrophobic tunnel unique to ABCA transporters, and two regulatory domains (RDs) (Figure S1A). Cryo-EM structures bracket the conformational cycle: the ATP-unbound state (PDB 5XJY,[10] since re-refined as 7ROQ,[11] and the independently determined 7TBY[12]) and the ATP/Mg²⁺-bound state (PDB 7TBW).[12] In the ATP-bound structure the NBDs are closed, TM1, TM2, TM7, and TM8 are repositioned and linked by a salt-bridge network, and the ECDs are rotated.[12] The ATP-unbound structure does not adopt a classical inward-facing TMD conformation,[10,13] which led to a lateral-access model in which cholesterol and phospholipids enter the transporter from the membrane plane through hydrophobic TMD grooves.[10,14] This model, however, rests on static structures.

Simulations have addressed parts of this picture. Coarse-grained (CG) simulations of the ATP-unbound structure in a phosphatidylcholine membrane without cholesterol showed outer-leaflet phospholipids entering the transmembrane cavity and transiently accumulating at a gateway at the base of the ECDs,[14] atomistic simulations in a heterogeneous membrane identified lipid-stabilizing interactions consistent with lateral access,[15] combined cryo-EM and simulation in nanodiscs showed that ABCA1 conformational changes induce membrane curvature,[16] and simulations of disease variants showed how NBD mutations disrupt ATP binding.[7] These studies examined single states or simplified membranes. No study has compared the ATP-unbound and ATP-bound states side by side in the same physiologically motivated, multicomponent membrane with enough independent replicas to separate state-dependent features from trajectory-to-trajectory noise.

Here we simulate both states of full-length human ABCA1, five independent 10 µs replicas each, in a seven-component macrophage-like bilayer and a matched protein-free control. We ask three specific questions. First, does nucleotide state change how often cholesterol flip-flops near the protein? Second, does it change how long cholesterol stays in contact with the transmembrane domains? Third, which lipid species does ABCA1 enrich in its first lipid shell, and is that enrichment state-dependent? We also ask whether lipids reach the ECD gateway identified in earlier simulations.[14] We first verify that each ensemble samples its intended endpoint geometry, and then compare the results with available experimental data (Table 1).

**Table 1.**
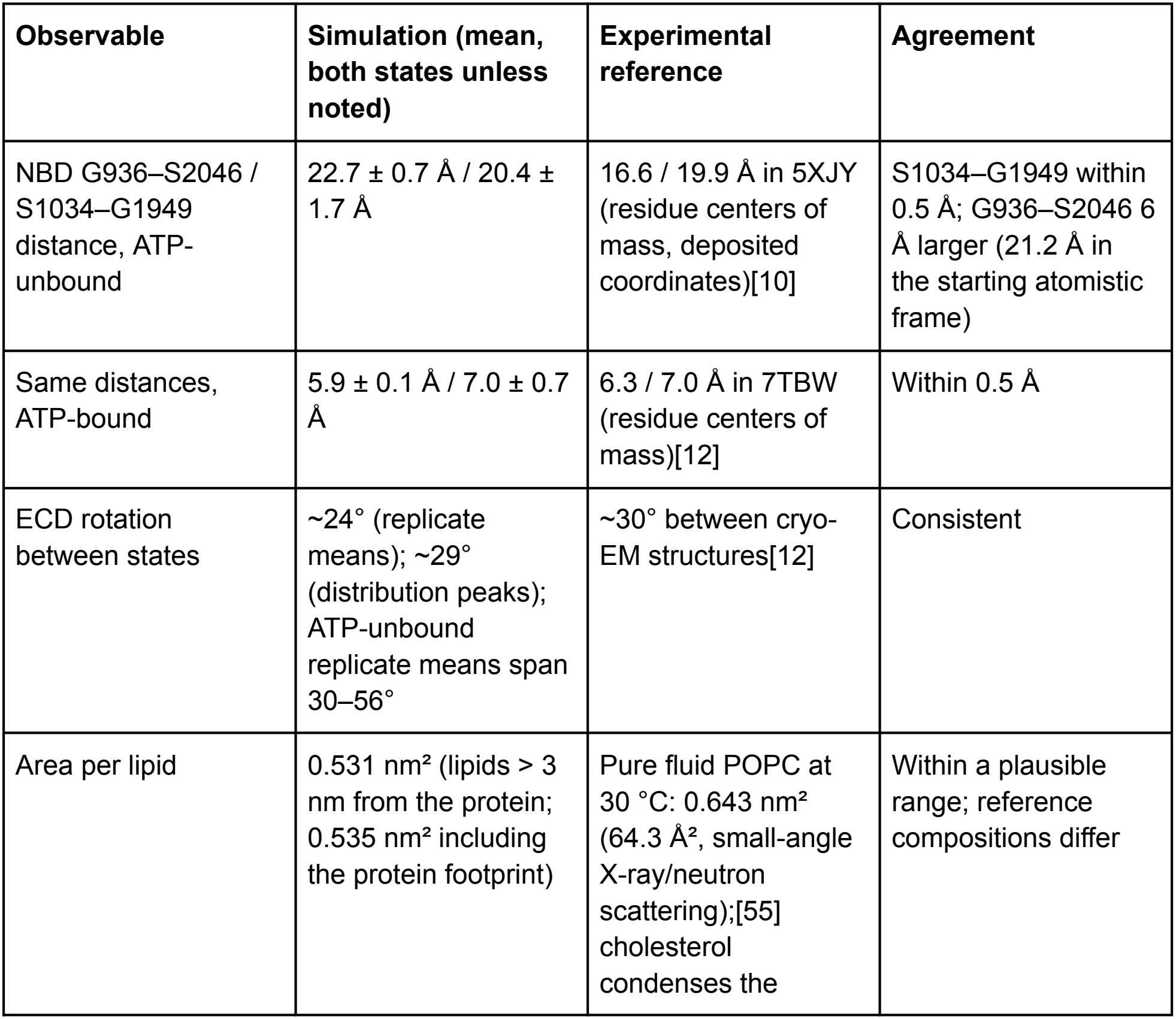
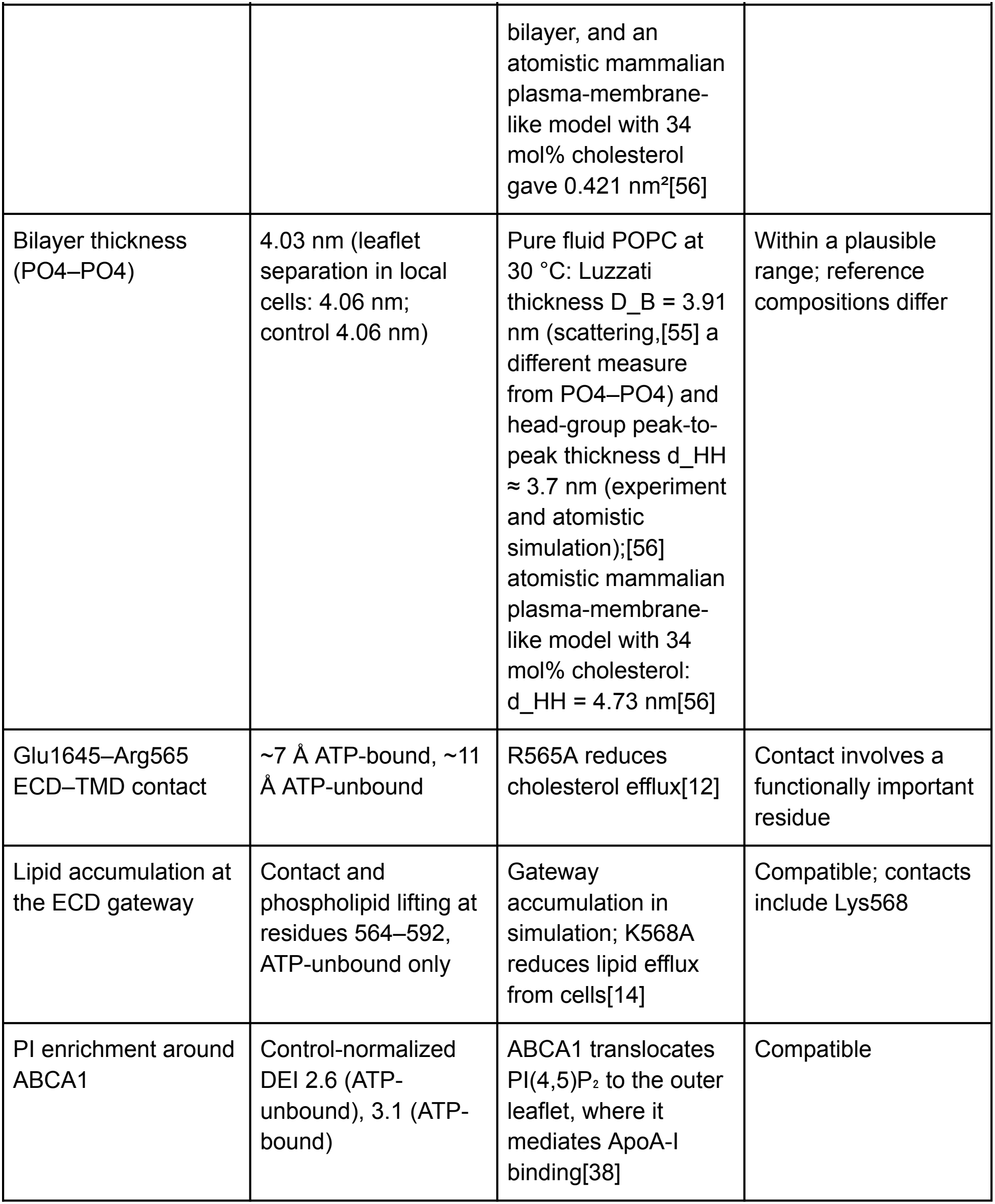
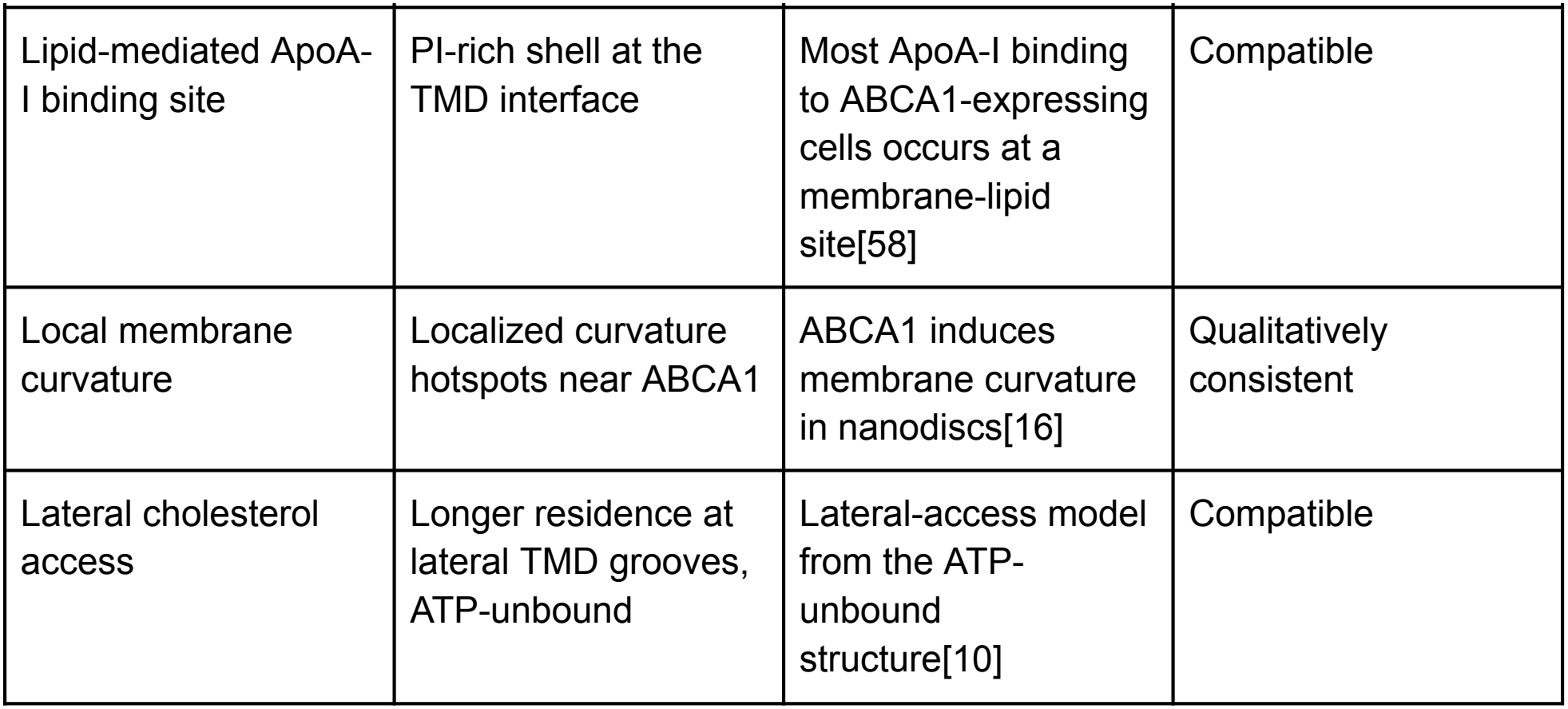
Simulation Observables Compared With Experimental Data.

| **Observable** | **Simulation (mean, both states unless noted)** | **Experimental reference** | **Agreement** |
|---|---|---|---|
| NBD G936–S2046 / S1034–G1949 distance, ATP-unbound | 22.7 ± 0.7 Å / 20.4 ± 1.7 Å | 16.6 / 19.9 Å in 5XJY (residue centers of mass, deposited coordinates)[10] | S1034–G1949 within 0.5 Å; G936–S2046 6 Å larger (21.2 Å in the starting atomistic frame) |
| Same distances, ATP-bound | 5.9 ± 0.1 Å / 7.0 ± 0.7 Å | 6.3 / 7.0 Å in 7TBW (residue centers of mass)[12] | Within 0.5 Å |
| ECD rotation between states | ~24° (replicate means); ~29° (distribution peaks); ATP-unbound replicate means span 30–56° | ~30° between cryo-EM structures[12] | Consistent |
| Area per lipid | 0.531 nm<sup>2</sup> (lipids > 3 nm from the protein; 0.535 nm<sup>2</sup> including the protein footprint) | Pure fluid POPC at 30 °C: 0.643 nm<sup>2</sup> (64.3 Å<sup>2</sup>, small-angle X-ray/neutron scattering);[55] cholesterol condenses the bilayer, and an atomistic mammalian plasma-membrane-like model with 34 mol% cholesterol gave 0.421 nm<sup>2</sup>[56] | Within a plausible range; reference compositions differ |
| Bilayer thickness (PO4–PO4) | 4.03 nm (leaflet separation in local cells: 4.06 nm; control 4.06 nm) | Pure fluid POPC at 30 °C: Luzzati thickness D_B = 3.91 nm (scattering,[55] a different measure from PO4–PO4) and head-group peak-to-peak thickness d_HH ≈ 3.7 nm (experiment and atomistic simulation);[56] atomistic mammalian plasma-membrane-like model with 34 mol% cholesterol: d_HH = 4.73 nm[56] | Within a plausible range; reference compositions differ |
| Glu1645–Arg565 ECD–TMD contact | ~7 Å ATP-bound, ~11 Å ATP-unbound | R565A reduces cholesterol efflux[12] | Contact involves a functionally important residue |
| Lipid accumulation at the ECD gateway | Contact and phospholipid lifting at residues 564–592, ATP-unbound only | Gateway accumulation in simulation; K568A reduces lipid efflux from cells[14] | Compatible; contacts include Lys568 |
| PI enrichment around ABCA1 | Control-normalized DEI 2.6 (ATP-unbound), 3.1 (ATP-bound) | ABCA1 translocates PI(4,5)P<sub>2</sub> to the outer leaflet, where it mediates ApoA-I binding[38] | Compatible |
| Lipid-mediated ApoA-I binding site | PI-rich shell at the TMD interface | Most ApoA-I binding to ABCA1-expressing cells occurs at a membrane-lipid site[58] | Compatible |
| Local membrane curvature | Localized curvature hotspots near ABCA1 | ABCA1 induces membrane curvature in nanodiscs[16] | Qualitatively consistent |
| Lateral cholesterol access | Longer residence at lateral TMD grooves, ATP-unbound | Lateral-access model from the ATP-unbound structure[10] | Compatible |

## Methods

### Study Design

Two systems were compared under identical conditions: ABCA1 in the ATP-unbound conformation (PDB 5XJY)[10] and in the ATP/Mg²⁺-bound conformation (PDB 7TBW).[12] Each was embedded in the same heterogeneous macrophage-like bilayer. Five independent 10 µs production simulations were run per state (50 µs per state, 100 µs with the protein). A protein-free bilayer of matching composition was simulated for 10 µs as a reference for intrinsic membrane properties (110 µs in total). All residue numbers follow the canonical human ABCA1 sequence (UniProt O95477) in both states. The coarse-grained ATP-unbound model retains the expression tags of the 5XJY construct (21 N-terminal residues, MADYKDDDDKSGPDEVDASGR, and 23 C-terminal residues, LEGSDEVDAVEGSHHHHHHHHHH), so its residue numbers in the simulation files are the canonical numbers plus 21; the ATP-bound model carries a C-terminal FLAG peptide (GDYKDDDDK) and uses canonical numbers directly. Both numberings were verified by aligning every residue of each model with UniProt O95477 (2,261 of 2,261 residues identical in both models). All analyses of the protein, and all protein–lipid analyses, use the 2,261 canonical residues only; the tag residues, which are disordered and cytosolic, were excluded.

### Starting Structures

ATP-unbound system. The ATP-unbound conformation was taken from PDB 5XJY.[10] The all-atom starting model, including the segments missing from the deposited coordinates, is the last frame of the 1 µs simulation in our earlier atomistic study,[15] in which the protein was equilibrated in a heterogeneous lipid bilayer with GROMACS 4.6.1;[17,18] this frame was the starting structure for coarse-graining. In the original 5XJY deposition the two regulatory domains are assigned in swapped positions, as reported by Sun and Li;[12] the 5XJY data have since been re-modeled with domain-swapped regulatory domains (PDB 7ROQ).[11] Because the RDs are cytosolic and distant from the lipid-facing surfaces analyzed here, no RD-dependent interaction is interpreted in this work.

ATP-bound system. The ATP/Mg²⁺-bound conformation was taken from PDB 7TBW,[12] the structure of a Walker B double mutant (E1058Q/E2070Q) that stabilizes the pre-hydrolysis, NBD-dimerized state. Residues absent from the 7TBW coordinates (342 of 2,270, in 16 segments including the C-terminal FLAG peptide) were modeled with MODELLER 10.4[19] on the canonical sequence, so the simulated protein carries the wild-type Glu at positions 1058 and 2070. One hundred models were built with the 7TBW chain A as template (99.2% sequence identity) and assessed with DOPE and GA341; model 58 (DOPE score −253,597; GA341 = 1.00; MODELLER objective function 35,950) was used. Martini 2 parameters for ATP and Mg²⁺ were prepared manually and added to the Vermouth force-field and mapping libraries. Mg²⁺ is a single hydrated ion bead of charge +2, as listed for magnesium in the Supporting Information of the Martini 3 paper,[20] with CHARMM all-atom parameters as the atomistic reference (https://mackerell.umaryland.edu/charmm_ff.shtml); the ATP topology follows the published Martini parameterization of nucleotide cofactors[21] (parameter files from the Martini website, https://www.cgmartini.nl, force-field parameters, “others”, and the CHARMM all-atom ATP parameters). Both were used with the Martini 2 force field.[22] Because the Martini 2 ion file contains no magnesium (it has Na⁺, Cl⁻ and Ca²⁺), Mg²⁺ is represented, following the Martini 3 listing, as a single hydrated +2 bead (type Qd) that interacts through the standard Martini nonbonded matrix and occupies the structural Mg²⁺ sites of the NBDs; it is not intended to model specific magnesium coordination chemistry.

### Force Field and Coarse-Graining

Both structures were coarse-grained with the Martini 2.2 protein force field[23,24] using martinize2 within Vermouth 0.9.6.[25] Lipids, ions and water come from the Martini 2.0 parameter set (lipid collection of June 2015, ion file and Martini 2 bead definitions as distributed with the force field).[22,26] An elastic network (force constant 500 kJ mol⁻¹ nm⁻²; cutoff range 0.5–0.9 nm) was applied to backbone beads to maintain secondary and tertiary structure,[27–29] with side-chain corrections enabled to improve protein–lipid interface sampling.[30] A separate network was built for each state from its own reference structure (9,322 and 11,041 elastic bonds in the ATP-unbound and ATP-bound models). Each state is thereby held near its own cryo-EM geometry, so that lipid observables can be attributed to a defined conformation. Protonation states and charges: Martini 2.2 does not treat protonation dynamically; side-chain charges are fixed at neutral pH (Arg and Lys +1, Asp and Glu −1, all other side chains uncharged). Histidine is represented by its neutral bead set because a cationic histidine is not available in this force-field version, so histidine protonation and other pH-dependent charge changes are not captured by these simulations. The net charge of the protein is −22 in the ATP-unbound model (including the expression tags) and −15 in the ATP-bound model, and the two ATP molecules carry −8; the systems were neutralized as described under System Assembly.

Choice of force field. We used the Martini 2 force field,[22] which provided a complete and mutually consistent parameter set for the seven lipid species of the bilayer, ATP and Mg²⁺ when the systems were built, before the refined Martini 3 lipidome[31] was published; Martini 3[20] also revises the phosphoinositide parameters[32] (see Limitations). An earlier CG study of ABCA1 used the Martini force field with an elastic network and the same 5XJY starting structure.[14] Both states were simulated with an identical force field, membrane and protocol, so they are compared on equal terms, and PI enrichment is expressed relative to bulk composition and to a protein-free control membrane.

### Membrane Composition and Leaflet Symmetry

The coarse-grained protein was embedded with INSANE[33] in a bilayer of POPC (3,003 lipids), POSM (1,001), cholesterol (1,417), POPI (833), POPE (1,001), POPS (667), and LPC (416), with the composition of the ∼12 nm-diameter nascent HDL particles (peak II) formed by ABCA1-mediated lipid efflux from J774 macrophages: phospholipid classes of 43% PC, 15% SM, 6% lyso-PC, 14% PE, 10% PS and 12% PI, and a free cholesterol-to-phospholipid ratio of 1:5 (17 mol% cholesterol overall).[34] Both leaflets were assembled with identical target mole fractions (POPC 36%, POSM 12%, LPC 5%, POPE 12%, POPS 8%, POPI 10%, cholesterol 17%), giving, as built for the ATP-unbound system, 4,165 lipids in the upper and 4,173 in the lower leaflet (Figure S1C); cholesterol exchanges between the leaflets during the runs, so its instantaneous per-leaflet count varies. Lipid parameters are those of the Martini 2 lipidome (https://cgmartini.nl/docs/downloads/force-field-parameters/martini2/lipidome.html),[22,26] which contains all seven species; in the POPI topology the inositol head group (three beads bound to PO4) is based on atomistic phosphatidylinositol simulations (López et al.[35]), and Ingólfsson et al.[36] is the second reference listed in the topology file.

In macrophages, phosphoinositides such as PI(4,5)P₂ reside on the cytosolic face of the plasma membrane, where their local levels change dynamically, for example during phagocytosis.[37] The bilayer used here contains unphosphorylated PI (POPI) in both leaflets and no phosphorylated phosphoinositides. We used a compositionally symmetric bilayer deliberately. A symmetric bilayer imposes no leaflet gradient, so any leaflet-specific lipid redistribution that develops around the protein is attributable to the protein rather than to the starting composition, and a single bulk reference can be used for both leaflets. Because ABCA1 has been shown experimentally to translocate PI(4,5)P₂ to the outer leaflet,[38] an outer-leaflet PI population is also physiologically relevant to ABCA1-expressing cells. We report enrichment separately for each leaflet so that the inner-leaflet (cytosolic) signal can be assessed on its own.

### System Assembly

Each protein system was neutralized with Na⁺ counterions (1,522 Na⁺, ATP-unbound; 1,520 Na⁺ and 2 Mg²⁺, ATP-bound) and solvated with Martini water; no additional salt was added. The ATP-unbound system contained 513,350 CG beads: one ABCA1 chain (2,261 canonical residues plus 44 tag residues), 8,338 lipids, 413,693 water beads, and 1,522 Na⁺ ions. The ATP-bound system contained 512,569 beads: one ABCA1 chain (2,261 canonical residues plus 9 tag residues), two ATP molecules, 8,342 lipids, 412,935 water beads, 1,520 Na⁺ and 2 Mg²⁺.

The boxes were built at 50 × 50 × 25 nm³ and measured 47.9 × 47.9 × 25.7 nm³ (ATP-unbound) and 47.9 × 47.9 × 25.6 nm³ (ATP-bound) after equilibration; during production they relaxed to 47.14 ± 0.01 × 47.14 ± 0.01 × 26.46 ± 0.01 nm³ and 47.21 ± 0.01 × 47.21 ± 0.01 × 26.34 ± 0.01 nm³ (mean ± SD of replicate means). The protein-free control (160,833 beads: 8,448 lipids, 65,117 water beads, 1,520 Na⁺) had matching lipid composition in a 47.3 × 47.3 × 7.7 nm³ box (Figure S1B). The extracellular domains point toward +z in the ATP-unbound system and toward −z in the ATP-bound system; leaflets and all side-dependent quantities are defined relative to the extracellular domains.

### Simulation Protocol

All simulations were run with GROMACS 2021.1, 2021.2 and 2022.3 (2018.1 for the energy minimization of the ATP-unbound system; the version of every run is listed in Table S1).[17,18] Each system was energy-minimized for up to 150,000 steepest-descent steps, with backbone constraints temporarily converted to flexible bonds (-DFLEXIBLE) to avoid LINCS failures. Each system was then equilibrated for 3 ns (150,000 steps) with a 20 fs time step, with velocities generated at 300 K, temperature held at 300 K by the velocity-rescaling thermostat (τT = 1 ps), and pressure held at 1 bar by semi-isotropic Berendsen coupling (τP = 4 ps, compressibility 4.5 × 10⁻⁵ bar⁻¹). Backbone position restraints generated by martinize2 were never activated (-DPOSRES was not defined), so protein structure was maintained solely by the elastic network.

Production runs used the leap-frog integrator with a 20 fs time step. Temperature was held at 300 K with the velocity-rescaling thermostat (coupling constant 1 ps),[39] with protein, lipids, water and Na⁺ coupled separately (and, in the ATP-bound system, ATP and Mg²⁺ as further groups). Pressure was held at 1 bar with semi-isotropic Parrinello–Rahman coupling (coupling constant 12 ps, compressibility 3 × 10⁻⁴ bar⁻¹).[40] Nonbonded interactions used the Verlet cutoff scheme (neighbor list updated every 20 steps; buffer tolerance 0.005) with a 1.1 nm cutoff; Lennard-Jones interactions were shifted to zero at the cutoff (potential-shift), and electrostatics were treated with the reaction-field method (εr = 15, εrf = 0). Constraints in the Martini topologies were handled with the GROMACS defaults (LINCS, order 4, one iteration), as confirmed in the run input files. Coordinates were written every 20 ps (compressed precision 0.01 nm). For analysis, trajectories were corrected for periodic boundaries, reduced to protein and lipids, and saved every 1 ns.

### Replicas, Random Seeds, and Convergence

Initial velocities for each replica were generated with a random seed (gen_seed = −1; not recorded). The seed stored in the run input files, the integrator seed (ld-seed) that drives the velocity-rescaling thermostat, is listed for every replica in Table S2. All five replicas of a state started from the same equilibrated coordinates (identical in the five run input files) and differ in their initial velocities and thermostat seeds. Convergence was assessed by (i) protein RMSD and radius of gyration plateaus, (ii) area per lipid and bilayer thickness plateaus, (iii) the time evolution of the number of cholesterol and POPI molecules in the protein contact shell, and (iv) block analysis of the depletion–enrichment index over the first and second halves of each trajectory. The cholesterol shell was converged (DEI 0.85 versus 0.85 in the first and second half, ATP-unbound; 0.63 versus 0.64, ATP-bound), whereas the POPI shell was still filling during the first microseconds (2.65 → 3.14, ATP-unbound; 3.22 → 3.75, ATP-bound), so the full-trajectory POPI enrichment slightly under-states the late-time value; the ordering of the states is the same in both halves and when the first microsecond is discarded. No frames were discarded in the analyses reported here unless stated.

### Protein Structural Analysis

RMSD, per-residue RMSF, and radius of gyration were computed for the 2,261 canonical residues (expression tags excluded) by mass-weighted least-squares fitting to the first frame of each replicate, with the Martini bead masses (Note S3; equivalent to gmx rms, gmx rmsf -res and gmx gyrate; implemented in MDAnalysis), after correcting for periodic boundaries. B-factors were calculated as B = 8π²⟨u²⟩. The RMSD between the two atomistic starting structures was computed over the 2,261 canonical Cα atoms after least-squares superposition (MDAnalysis). Collective domain motions were characterized by principal component analysis of the backbone beads of the canonical residues with the same superposition, implemented in ProDy.[41]

### Membrane Properties

Leaflets were assigned with the AssignCurvedLeaflets module of LiPyphilic[42] using PO4 beads of phospholipids and the ROH bead of cholesterol (local-neighborhood cutoff 15 Å; midplane cutoff 12 Å). The upper leaflet is the leaflet on the side of the extracellular domains and the lower leaflet is the opposite one. Area per lipid (APL) was computed by 2D Voronoi tessellation[43] of lipid bead positions (GL1/GL2 and AM1/AM2 for phospholipids; ROH for cholesterol). The Voronoi cells of a leaflet tile the whole box, so the mean over all lipids also contains the area occupied by the protein itself (footprint, measured as the convex hull of the backbone beads projected onto the membrane plane, 59.2 ± 6.4 nm² in the ATP-unbound and 61.8 ± 0.9 nm² in the ATP-bound state, 2.7% of the membrane area of 2,226 nm²); we therefore report the APL of the lipids more than 3 nm (lateral) from the nearest protein bead, together with the all-lipid value. Bilayer thickness was computed from phospholipid PO4 beads with the MembThickness module.

### Inter-Residue Distances, Salt Bridges, Cavity Volume, and Domain Orientation

Center-of-mass distances were computed frame-wise with MDAnalysis,[44] using the Martini bead masses (Note S3), for the NBD motif residue pairs G936–S2046 and S1034–G1949 and for the ECD–TMD residue pairs shown in Figure 1E. These residues were selected from the contacts described in the cryo-EM study of the two states,[12] so that the simulated distances can be compared with the experimental structures. The starting-structure values in Figure 1 are the distances in the coordinates before minimization. Salt bridges between basic (Arg, Lys) and acidic (Asp, Glu) residues were defined by a 0.6 nm cutoff between residue centers of mass (Martini bead masses, Note S3), evaluated every 10 ns; pairs present in at least 70% of the frames in all five replicates of a state were classified as persistent, and as intra- or inter-domain according to the domain boundaries. Domain boundaries were ECD1 46–630, ECD2 1366– 1640, TMD1 1–45 and 631–902, TMD2 1327–1365 and 1641–1906, NBD1 903–1147, NBD2 1907–2143, R1 1148–1326, and R2 2144–2261. Cavity volume was computed with CICLOP[45] in frames taken every 100 ns over 0–10 µs. In each frame the principal axis that CICLOP uses to orient the protein was directed from the NBDs toward the ECDs, and volumes were assigned to 6 Å slabs by height relative to the center of the backbone beads of TM1–TM12, so that the two states are compared at matched positions; the membrane span was taken as ±18 Å around this center. Replica means were compared with two-tailed Welch’s t-tests. Tilt angles were computed as θ = arccos(p̂ · n̂), where p̂ is a principal axis and n̂ is the membrane normal (the z axis of the flat bilayer), with hemisphere correction. ECD tilt used the principal axis of the ECD1 and ECD2 backbone beads together (residues 46–631 and 1366–1641). The orientation of TMD1 and TMD2 was the angle between the membrane normal (z axis) and the principal axis of the backbone beads of residues 747–845 (TM5/TM6; TMD1) and 1765–1873 (TM11/TM12; TMD2), and the inter-TMD angle the angle between the two axes. As a sensitivity test, each axis was also fitted to the backbone beads of all six helices of a domain (helix limits as given under Cholesterol Flip-Flop) in frames taken every 100 ns.

**Figure 1.**
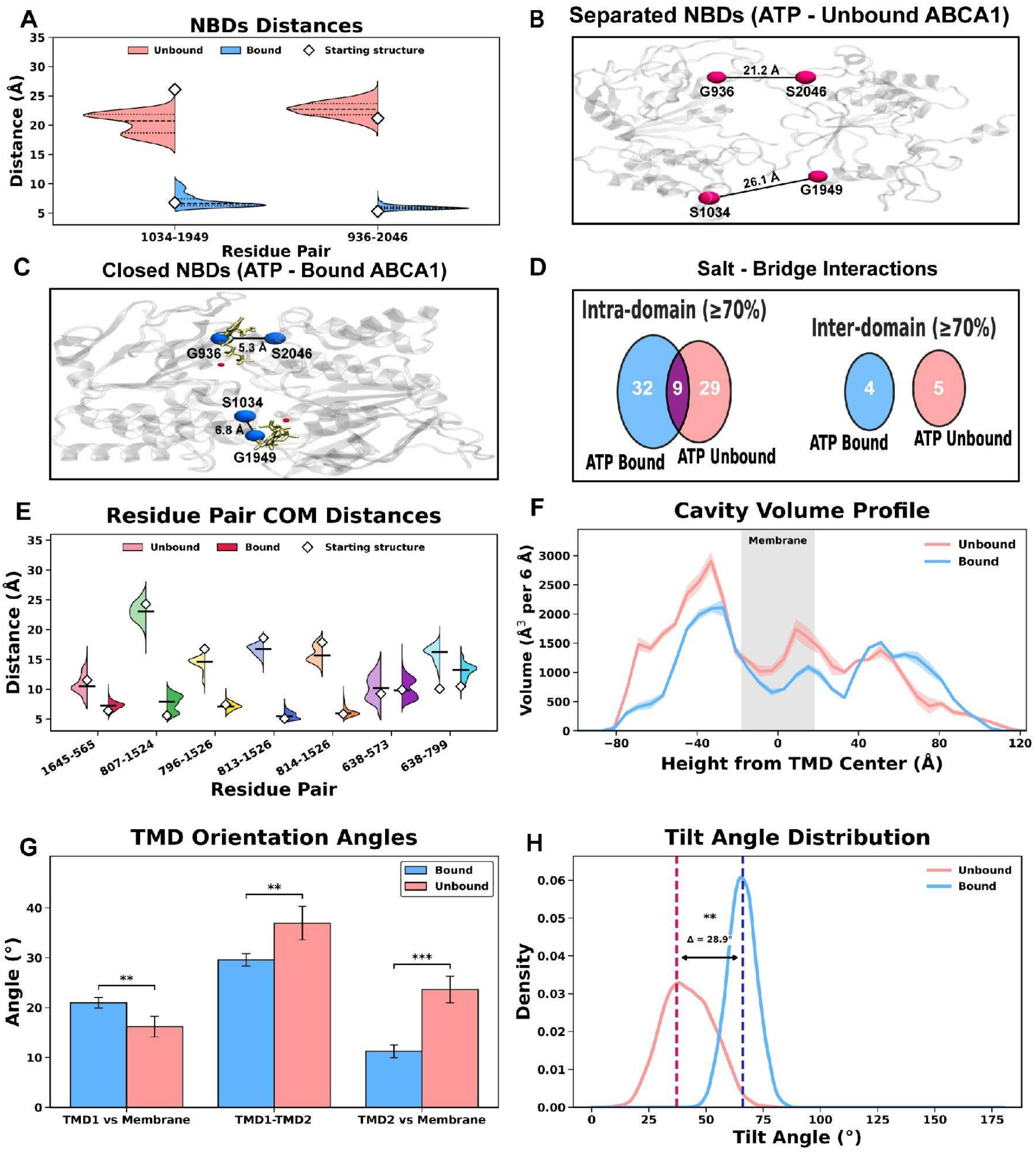
State-dependent conformational organization and domain coupling in human ABCA1. (A) Distances between conserved Walker A/Walker B and signature-motif residues of the two NBDs in the ATP-unbound and ATP-bound states; open diamonds mark the distance in the starting structure of each simulation. (B) G936–S2046 and S1034–G1949 distances in the ATP-unbound starting structure; NBDs as white cartoon, residues as pink spheres. (C) The same distances in the ATP-bound starting structure; residues as blue spheres, ATP as sticks, Mg²⁺ as red spheres. (D) Persistent intra- and inter-domain salt bridges present in all five replicas of each state (0.6 nm residue center-of-mass cutoff; ≥70% occupancy): 41 intra-domain pairs in the ATP-bound and 38 in the ATP-unbound state, 9 shared; 4 and 5 inter-domain pairs. (E) Distances between selected ECD–TMD residue pairs; each split violin shows the ATP-unbound state (left, light) and ATP-bound state (right, dark), with open diamonds marking the starting structure. (F) Cavity volume in 6 Å slabs against height from the center of the transmembrane domain (positive toward the ECDs); gray band, membrane span (±18 Å); shading, mean ± SD across five replicas. (G) Tilt from the membrane normal of the TM5/TM6 (TMD1; residues 747–845) and TM11/TM12 (TMD2; residues 1765–1873) helix-pair axes and the angle between them (replicate means ± SD). Axes fitted to all six helices of each domain give a different ordering (see text). (H) ECD tilt relative to the membrane normal: peaks at ∼66° (ATP-bound) and ∼37° (ATP-unbound), Δ ≈ 28.9° (replicate means 65.8 ± 1.6° versus 42.2 ± 9.8°, P = 0.005, Welch’s t-test).

### Protein–Lipid Interactions and Depletion–Enrichment Index

Residue-wise protein–lipid contacts and durations were computed with ProLint[46] using a 0.6 nm cutoff. The contact duration of a residue is the ProLint longest duration, that is, the largest total time that any single lipid molecule spent in contact with it, summed over all its visits, averaged over the five replicas. The size of the protein–lipid interface was the number of canonical residues with at least one bead within 0.6 nm of a lipid bead, averaged over frames (every 10 ns). Because the ATP-unbound conformation exposes a larger membrane-contact interface, we expressed lipid interactions as a depletion–enrichment index (DEI). In each frame, lipids with any bead within 0.6 nm of the protein (canonical residues) formed the contact shell; the local mole fraction of each species was its shell count divided by the total shell count, averaged over frames; DEI is this local mole fraction divided by the bulk mole fraction of the same species. DEI > 1 indicates enrichment and DEI < 1 depletion. DEI was computed per replicate and per leaflet. Because the chance that a lipid has a bead in a thin shell depends on its size (small molecules such as cholesterol are less likely than phospholipids to have one), the same calculation was applied to the protein-free control using a virtual cylinder of comparable footprint area (52.7 nm², radius 4.10 nm; the footprint of ATP-unbound replicate 1) placed at the box center and at ten random positions per frame, in five 2 µs blocks. This null DEI was 0.70 (cholesterol), 0.84 (LPC), 1.08 (POPC), 1.09 (POPE), 1.12 (POPI), 1.07 (POPS) and 1.03 (POSM), and the raw DEI divided by it is reported as the control-normalized enrichment (Figure 3E). Two-dimensional lipid density maps were built from the XY positions of the cholesterol ROH and POPI PO4 beads over all frames (150 × 150 bins spanning the initial box; histograms normalized to unit integral, i.e. probability density per nm², averaged over the five replicates and smoothed with a Gaussian of 1.5 bins; color scale 0–6 × 10⁻⁴ nm⁻²). Each lipid was assigned to a leaflet once, from the first frame, with the LiPyphilic leaflet assignment described above; the cholesterol maps show the cholesterol that started in the upper (extracellular-side) leaflet, and the POPI maps include both leaflets. Maps are plotted in simulation-box coordinates; the ATP-bound system is oriented with its ECDs toward −z, so its maps are viewed from the cytosolic side. The protein-free control bilayer undulates by several nanometers in its 7.7 nm high box and crosses the periodic z boundary, so its thickness was computed as the periodic z separation of the PO4 beads of the two leaflets in 6 × 6 xy cells, averaged with lipid-count weights; the same measure was applied to the protein systems for comparison.

POPI contacts were further decomposed into head-group beads (C1, C2, C3, PO4) and acyl-tail beads (C1A, D2A, C3A, C4A, C1B, C2B, C3B, C4B); glycerol beads (GL1, GL2) were excluded. A residue was scored as contacting a region if any of its beads lay within 0.6 nm of any bead of that region (MDAnalysis capped_distance with periodic correction). Enrichment of the basic residues Lys and Arg among the 50 residues with the highest contact frequency, relative to their frequency across the protein, was tested with Fisher’s exact test.

ECD gateway analysis. The gateway at the base of the ECDs was taken as residues 564–592, following Segrest et al.[14] Over 1–10 µs, in frames taken every 100 ns, a lipid was in contact if any of its beads lay within 0.6 nm of any gateway bead. For each phospholipid that started in the extracellular leaflet, height was measured from its PO4 bead toward the extracellular side, relative to a local membrane plane defined as the median PO4 position of these lipids in an annulus 25–50 Å (lateral) from the gateway centroid; a lipid was counted as raised if it was at least 10 Å above this plane and within 25 Å laterally. A 6 Å height threshold and a 30–60 Å annulus were used as sensitivity tests. Enrichment among contacting lipids is the fraction of contacts made by a species divided by its fraction of all lipids. Replica means were compared with two-tailed Welch’s t-tests.

### Cholesterol Flip-Flop

Flip-flop events were identified with the LiPyphilic FlipFlop module[42] using a 12 Å midplane buffer; an event was counted only if the molecule remained in its new leaflet for at least 10 consecutive frames (10 ns).[47] The module also lists transitions that return to the original leaflet (flagged as failed); these are not flip-flops and were excluded, and each event was attributed to the molecule it belongs to (the module reports 0-based residue indices). Each event was placed at the position of the cholesterol in its last frame in the original leaflet, and assigned to the distance of its ROH bead from the nearest protein bead (0–6, 6–12, 12–24, 24–48 Å and > 48 Å, bulk) and, for comparison with a 50 Å disc around the protein center of mass. The rate in a region is the number of successful events divided by the mean number of cholesterol molecules in the region and the simulation time (per molecule per second); this normalizes by the molecules that can actually flip, because the protein itself occupies much of a 50 Å disc. The same per-molecule rate was computed for the protein-free control (single run; spread from five 2 µs blocks). Midplane residence time was the longest contiguous run of frames within the midplane buffer during an event. Each near-protein event (within the 50 Å disc) was assigned to the transmembrane helix of the nearest backbone bead at the transition frame (TM1 22–45, TM2 630–663, TM3 678–705, TM4 716–741, TM5 747–768, TM6 821–845, TM7 1349–1365, TM8 1640–1678, TM9 1696–1721, TM10 1737–1756, TM11 1765–1786, TM12 1850–1873; limits from the secondary structure of the 7TBW coordinates, DSSP). CRAC and CARC motifs were identified from the consensus patterns (L/V)-X₁₋₅-Y-X₁₋₅-(K/R) and (K/R)-X₁₋₅-(Y/F)-X₁₋₅-(L/V),[48] and their enrichment among residues within 6 Å of transiting cholesterol was tested with Fisher’s exact test against the residues of the transmembrane domains, the only part of the protein that cholesterol can reach.

### Bilayer Curvature

Mean curvature was computed with MembraneCurvature 0.0.2[49] (MDAnalysis 2.0.0) on a 24 × 24 grid of the PO4 beads of each leaflet over all frames and averaged over the trajectory. Curvature is signed relative to the extracellular direction in both states: because the ATP-bound system is oriented with its ECDs toward −z, its box-frame values were multiplied by −1. One-dimensional profiles along x were obtained by averaging over y. Inter-leaflet asymmetry was quantified per replicate as Cohen’s d between extracellular- and cytosolic-leaflet curvature distributions.

### Visualization

Representative CG snapshots were backmapped to atomistic resolution with CG2AT2[50] for rendering only. Figures were prepared with UCSF Chimera,[51] UCSF ChimeraX,[52] PyMOL, [53] and VMD.[54]

### Statistical Analysis

The replicate was the unit of analysis: per-frame quantities were averaged within each trajectory, and the five per-replicate means per state were compared, avoiding pseudoreplication from correlated frames. Between-state comparisons (DEI, flip-flop rate, ECD tilt, domain angles) used two-tailed Welch’s t-tests in SciPy. Local versus bulk flip-flop rate and upper versus lower DEI, measured within the same trajectories, were compared with two-tailed paired t-tests. Curvature asymmetry was assessed from the sign and magnitude of the five per-replicate Cohen’s d values. P values are reported unadjusted; within the seven-species DEI comparison, the POPI and cholesterol differences remain significant after Bonferroni correction for seven tests (α = 0.0071), whereas the POPE difference does not and is reported as nominal. Values are mean ± SD across replicates, except DEI, flip-flop rates, contact-interface counts, per-residue POPI contact frequencies, and curvature profiles, which are mean ± SEM.

## Results

### ABCA1 and the Bilayer Are Stable Across All Replicas

The RMSD between the two atomistic starting structures (2,261 canonical Cα atoms after least-squares superposition) was 2.49 nm, confirming that they are distinct endpoints. Protein RMSD (2,261 canonical residues) plateaued at 0.57 ± 0.11 nm (ATP-unbound; one replica at 0.75 nm, the others 0.48–0.55 nm) and 0.52 ± 0.02 nm (ATP-bound) (Figure S2A); the lower plateau of the ATP-bound state is consistent with the more compact 7TBW architecture. The radius of gyration was 5.92 ± 0.04 nm (ATP-unbound) and 5.54 ± 0.02 nm (ATP-bound) in all replicas (P = 9.3 × 10⁻⁷; Figure S2B). The ATP-bound state remained NBD-closed throughout, and no domain dissociation or unfolding occurred in any replica. The highest flexibility was at the ECD1 extremities and the NBDs (Figure S2C,D), the regions that differ most between 5XJY and 7TBW.[10] The bilayer was stable, with an area per lipid of 0.531 nm² (lipids more than 3 nm from the protein; 0.535 nm² including the protein footprint) and a thickness of 4.03 nm, within experimental and atomistic reference ranges (Figure S2E,F; Table 1).[55,56] The protein-free control had the same area per lipid (0.532 nm²) and the same thickness (leaflet separation in local cells: 4.06 nm for the control and for both protein systems) (Figure S2G,H).

### Each Ensemble Samples Its Intended Endpoint Geometry

The NBDs stayed closed in the ATP-bound state and open in the ATP-unbound state in every replica (Figure 1A–C). In the ATP-bound state the G936–S2046 and S1034–G1949 distances were 5.9 ± 0.1 and 7.0 ± 0.7 Å (starting structure 5.3 and 6.8 Å), with ATP coordinated. In the ATP-unbound state the NBDs remained separated, at 22.7 ± 0.7 (G936–S2046) and 20.4 ± 1.7 Å (S1034–G1949). The S1034–G1949 distance relaxed by about 6 Å from the starting structure (26.1 Å), whereas G936–S2046 stayed near its starting value (21.2 Å). Persistent salt bridges (≥70% occupancy in all five replicas) numbered 38 intra-domain and 5 inter-domain in the ATP-unbound state and 41 and 4 in the ATP-bound state, with 9 intra-domain pairs shared (Figure 1D; Figure S3A–D). The salt-bridge networks of the two states are thus of similar size but largely different in composition. These observables confirm that each ensemble samples its intended state.

ECD–TMD distances differed between states for most residue pairs (Figure 1E). The Glu1645–Arg565 contact was maintained at 7.2 ± 0.4 Å in the ATP-bound state but extended to 10.8 ± 0.7 Å in the ATP-unbound state (P = 3.3 × 10⁻⁵). For Lys1524–Asp807 (7.7 versus 23.0 Å), Leu796–Trp1526 (7.2 versus 14.3 Å), Pro813–Trp1526 (5.6 versus 16.7 Å), Val814–Trp1526 (6.1 versus 16.0 Å), and Arg638–Glu799 (13.1 versus 16.0 Å), the ATP-bound distributions were narrower and shifted to shorter separations (all P < 0.001); Arg638–Tyr573 did not differ (10.1 versus 10.3 Å, P = 0.82). The ECD–TMD contacts are therefore closer and more tightly defined in the ATP-bound conformation. At CG resolution, these residue pairs are possible interactions.

Cavity volume was compared between states at matched heights relative to the center of the transmembrane domain (Figure 1F). Within the membrane span (±18 Å) it was about one-third smaller in the ATP-bound state (5.31 ± 0.07 versus 7.82 ± 0.51 × 10³ Å³; P = 3 × 10⁻⁴), and it was also smaller on the cytosolic side of this span (12.3 ± 0.1 versus 18.5 ± 0.5 × 10³ Å³; P = 5 × 10⁻⁶). The reduction continued into the base of the ECDs, up to about 40 Å above the transmembrane center, whereas more than 60 Å above it the ATP-bound cavity was larger (5.6 ± 0.2 versus 3.4 ± 0.3 × 10³ Å³; P = 5 × 10⁻⁶). Transmembrane helix orientation also differed between the states (Figure 1G; Figure S3E). For the axes of the TM5/TM6 (TMD1) and TM11/TM12 (TMD2) helix pairs, the TM11/TM12 axis was tilted by 23.6 ± 2.7° from the membrane normal in the ATP-unbound state and 11.2 ± 1.3° in the ATP-bound state (P = 1.1 × 10⁻⁴), the TM5/TM6 axis by 16.2 ± 2.1° and 20.9 ± 1.1° (P = 0.004), and the angle between the two axes was 36.9 ± 3.4° versus 29.6 ± 1.2° (P = 0.006). When each axis is fitted to all six helices of a domain, the picture changes: TM1–TM6 tilt 31 ± 4° versus 39 ± 1° (P = 0.009), TM7–TM12 14 ± 3° versus 24 ± 2° (P = 3 × 10⁻⁴), and the angle between the domain axes is 43 ± 2° versus 61 ± 1° (ATP-unbound versus ATP-bound; P = 2 × 10⁻⁵). Both measures show a state-dependent rearrangement of the transmembrane helices; the relative uprightness of the two domains depends on which helices define the axes.

The ECD tilt was 42.2 ± 9.8° (ATP-unbound) versus 65.8 ± 1.6° (ATP-bound) in the replicate means (P = 0.005); the ATP-unbound replicas sampled a broad range of mean tilts (30–56°) whereas the ATP-bound replicas were tight (64–67°), so the replicate means differ by ∼24° and the peaks of the pooled distributions, at 37° and 66°, by ∼29° (Figure 1H; Figure S3F).

### Cholesterol Is Retained Longer at the Lateral TMD Grooves of the ATP-Unbound State

We identified residues that sustained long cholesterol contacts in all five replicas of a state (Figure S3G,H). Residues were ranked by mean contact duration. In the ATP-unbound state, the nine longest-contacting residues were Ile691, Ser688, Leu15, Arg18, Asn14, Leu25, Pro692, Ser689, and Val695 (5.1–7.7 µs; Figure 2A). Polar residues are positioned near the cholesterol hydroxyl and hydrophobic residues near the sterol rings, a pattern compatible with the amphipathic character of the lateral grooves; at CG resolution these are possible contacts. In the ATP-bound state, the nine longest-contacting residues were all in TMD2: Val1711, Leu1743, Ala1739, Thr1715, Leu1742, Ile1718, Tyr1710, Ala1714, and Leu1740 (3.2–3.6 µs; Figure 2B), about half the durations of the ATP-unbound state. The difference does not depend on the cutoff: 36 residues reached a mean of 2.5 µs in the ATP-unbound state against 9 in the ATP-bound state, and 9 against none reached 5 µs. Durations varied considerably between replicas (Figure 2).

**Figure 2.**
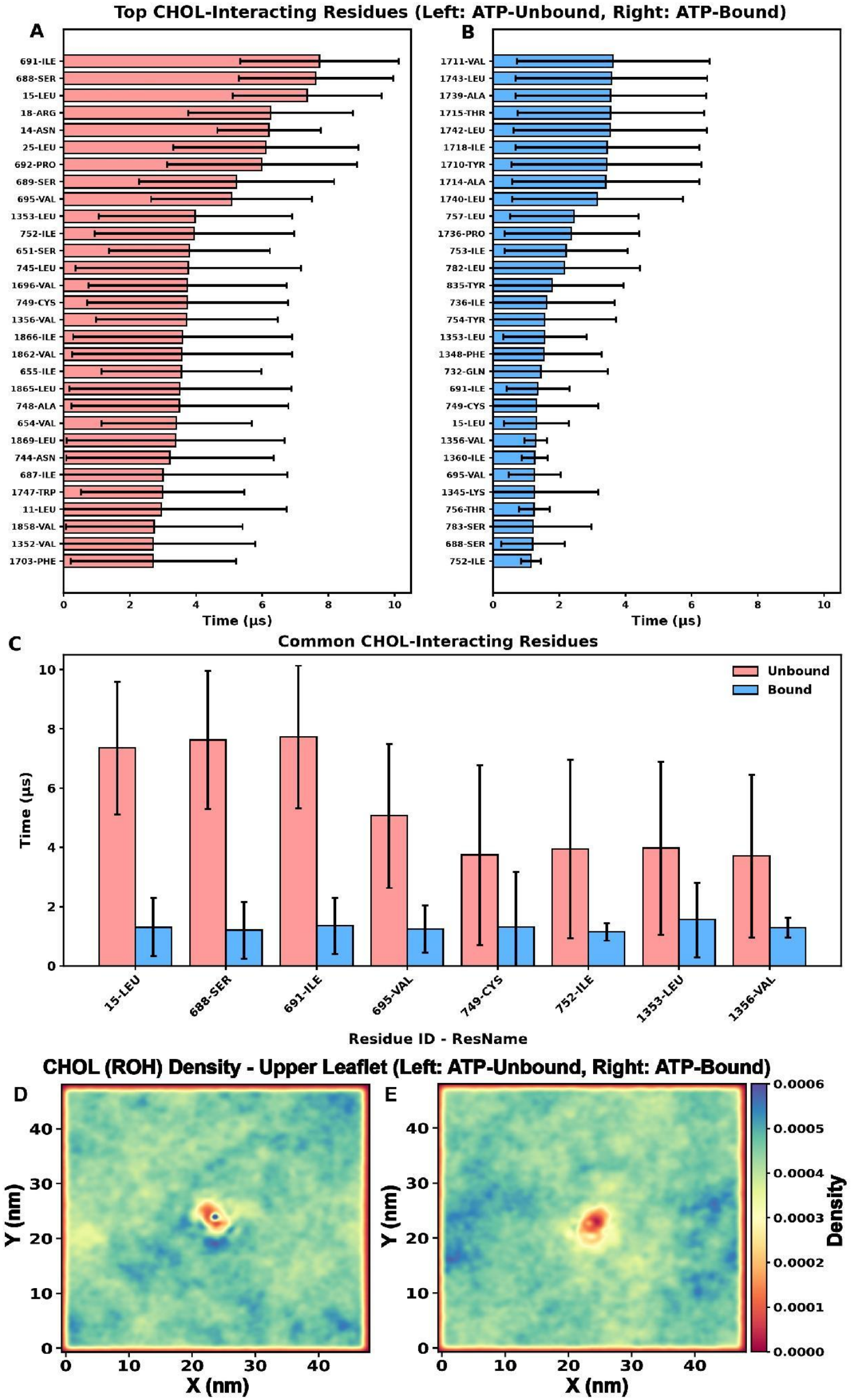
Cholesterol interaction patterns of ABCA1 in the ATP-unbound and ATP-bound states. (A) The 30 residues with the longest cholesterol contact durations (total contact time of one cholesterol molecule; see Methods) in the ATP-unbound state, averaged over five replicas; only residues contacting cholesterol in all five replicas are shown; error bars, SD. (B) The same for the ATP-bound state; residues are mainly in TMD2, unlike the mixed TMD1/TMD2 distribution in (A). (C) Residues in the top 30 of both states, with their mean ± SD contact durations in each; all eight have longer durations in the ATP-unbound state. (D, E) Cholesterol (ROH bead) density of the extracellular leaflet for the ATP-unbound (D) and ATP-bound (E) systems (ensemble mean of five replicas; normalized density). Maps are plotted in simulation-box coordinates; the ATP-bound system is oriented with its ECDs toward −z, so its maps are viewed from the cytosolic side.

Eight residues (Leu15, Ser688, Ile691, Val695, Cys749, Ile752, Leu1353, and Val1356) were among the top 30 cholesterol-interacting positions in both states (Figure 2C). Each had a substantially longer contact duration in the ATP-unbound state, matching the overall state-dependent reduction rather than equivalent engagement in both conformations. Ile752 lies three residues from Phe755, which faces a diphenoquinone oxygen in the top docking pose reported for the 5XJY structure,[57] and Val1356 lies four residues from Ile1360, which faces a hydroxyl group of probucol in the same study; these docking poses are consistent with a ligand-accessible groove at this site.

Upper-leaflet cholesterol density maps show a depleted zone around the protein in both states (Figure 2D,E); the zone is more irregular in the ATP-unbound and more compact in the ATP-bound state. The pattern recurs in every replica (Figure S4A–J) and in the ensemble averages (Figure S4U,V) and is absent from the protein-free control (Figure S4Y). The raw cholesterol DEI of the contact shell is below 1 in both states and significantly higher in the ATP-unbound state (0.85 ± 0.02 versus 0.63 ± 0.02; P = 6.3 × 10⁻⁵), but this partly reflects the shell definition: relative to the protein-free null, cholesterol is not depleted in the ATP-unbound shell (1.22 ± 0.03) and only slightly depleted in the ATP-bound shell (0.91 ± 0.03; Figure 3E), and cholesterol is 14.4 ± 0.3% of the shell lipids in the ATP-unbound and 10.7 ± 0.4% in the ATP-bound state (Figure S5F).

**Figure 3.**
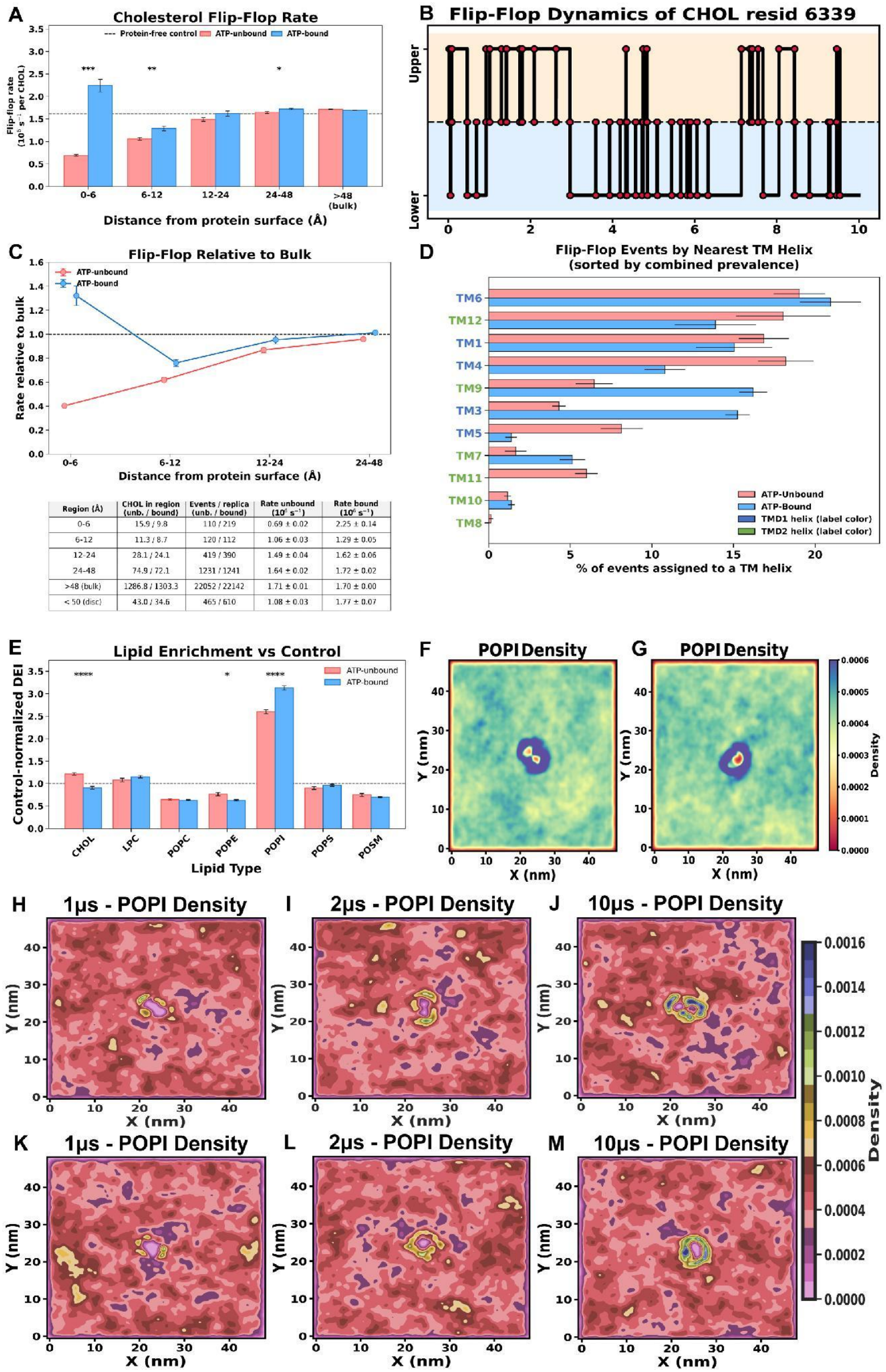
State-dependent lipid organization and cholesterol flip-flop around ABCA1. (A) Per-molecule cholesterol flip-flop rate as a function of the distance from the protein surface (mean ± SEM of five replicas; dashed line, protein-free control; Welch’s t-test between states, *P < 0.05, **P < 0.01, ***P < 0.001). (B) Representative transbilayer trajectory of one cholesterol molecule near the protein. (C) Rate relative to the bulk rate of the same simulation (mean ± SEM), with the mean number of cholesterol molecules per region, the events per replicate and the rates. (D) Percentage of near-protein flip-flop events assigned to each transmembrane helix; labels colored by domain (TMD1 blue, TMD2 green). (E) Depletion–enrichment index (DEI) of each lipid species within 0.6 nm of ABCA1 divided by the DEI of the same shell rule applied to a virtual cylinder in the protein-free control (dashed line, 1; mean ± SEM of five replicas; Welch’s t-test between states, *P < 0.05, ****P < 0.0001). (F, G) POPI (PO4 bead) density of both leaflets, ATP-unbound (F) and ATP-bound (G) (ensemble mean of five replicas; normalized density). (H–J) Cumulative POPI density after 1, 2 and 10 µs in replica 1 of the ATP-unbound state. (K–M) The same for the ATP-bound state. Maps are plotted in simulation-box coordinates; the ATP-bound system is oriented with its ECDs toward −z, so its maps are viewed from the cytosolic side.

### Cholesterol Flip-Flop Near the Protein Depends on Nucleotide State

Cholesterol flip-flop was analyzed per molecule (successful events only) as a function of the distance of the cholesterol from the protein surface. In the bulk (> 48 Å) the rate was 1.71 ± 0.01 (ATP-unbound) and 1.70 ± 0.00 (ATP-bound) × 10⁶ s⁻¹, 6% above the protein-free control (1.62 ± 0.02 × 10⁶ s⁻¹; single run, spread from five 2 µs blocks). In the contact shell (0–6 Å) the rate depended strongly on the nucleotide state: 0.69 ± 0.02 versus 2.25 ± 0.14 × 10⁶ s⁻¹ in the ATP-unbound and ATP-bound states (P = 3.2 × 10⁻⁴; Figure 3A), from about 110 and 219 events per replica; this is 0.40 and 1.32 times the bulk rate of the same simulation (paired P = 3.0 × 10⁻⁷ and P = 0.02; Figure 3C). The difference between the states was smaller at 6–12 Å (1.06 ± 0.03 versus 1.29 ± 0.05; P = 0.007) and not significant at 12–24 Å (1.49 ± 0.04 versus 1.62 ± 0.06; P = 0.10). Within 50 Å of the protein center of mass the rates were 1.08 ± 0.03 and 1.77 ± 0.07 × 10⁶ s⁻¹ (P = 1.7 × 10⁻⁴). A representative single-molecule trajectory shows a pause of a few nanoseconds at the bilayer midplane before completion (Figure 3B); the median midplane residence of the near-protein events was 4.0 ns (ATP-unbound) and 3.0 ns (ATP-bound) (median of the five replicate medians; P = 0.07, not significant; Figure S5A). Because Martini time scales are compressed relative to real time, we interpret these rates comparatively between states, not as absolute rates.

Near the protein, cholesterol flip-flop is therefore suppressed in the ATP-unbound state (0.40, 0.62 and 0.87 times the bulk rate at 0–6, 6–12 and 12–24 Å) and, in the ATP-bound state, slightly enhanced in the contact shell (1.32 times) and suppressed in the next shell (0.76 times at 6–12 Å). The protein surface is therefore not a general hot spot for cholesterol flip-flop: the ATP-bound state favors it there and the ATP-unbound state disfavors it. The bulk rate in the protein systems was 5–6% above the protein-free control, so the bulk region is a nearly unperturbed reference. Near-protein events were distributed around the protein (Figure S5B) and about 68% of them were closest to a protein segment outside the twelve transmembrane helices; of the events assigned to a helix, most were near TM1, TM4, TM6 and TM12 in both states, TM3 and TM9 were more prominent in the ATP-bound state, and TM4, TM5 and TM11 in the ATP-unbound state (Figure 3D). CRAC/CARC motif residues were enriched among the contacts of flip-flopping cholesterol in the ATP-unbound state (odds ratio 1.79, P = 0.002) but not in the ATP-bound state (1.09, P = 0.63; Figure S5C); the most frequently contacted motif residues lie in TMD2 and at TM5/TM6 (Figure S5D).

### Phosphatidylinositol Is Enriched in the Lipid Shell of ABCA1 in Both States

The ATP-unbound state has a ∼22% larger membrane-contact interface than the ATP-bound state (419 ± 8 versus 342 ± 4 residues within 0.6 nm of lipids; P = 1.4 × 10⁻⁶), which inflates raw contact counts. We therefore compared states by DEI, which normalizes the local mole fraction of each species to its bulk mole fraction and so controls for both interface size and abundance. POPI was the most strongly enriched species in both states: raw DEI 2.90 ± 0.05 (ATP-unbound) and 3.49 ± 0.05 (ATP-bound; P = 4.7 × 10⁻⁵), and 2.60 ± 0.05 and 3.13 ± 0.05 relative to the protein-free control (Figure 3E). Normalizing to bulk composition removed the apparent raw-occupancy differences for LPC, POPC, and POSM (Figure S5F).

The POPI-enriched shell appeared in all five replicas of both states (Figure 3F,G; Figure S4K–T) and in the ensemble averages (Figure S4W,X), and was absent from the protein-free control (Figure S4Z). Small POPI clusters formed early and grew into a stable ring around the TMD interface by 10 µs (Figure 3H–M), and the number of POPI molecules in the contact shell reached a plateau well within the trajectory length (Figure S5G,H).

Two controls address whether this enrichment is a property of the protein rather than of the lipid model. In the protein-free control, applying the same shell definition to a virtual cylinder of comparable footprint gave a POPI DEI of 1.12 ± 0.00 (mean ± SD of five 2 µs blocks), close to 1, so POPI does not self-aggregate to a comparable extent without the protein. Resolved by leaflet, POPI DEI was 2.59 ± 0.06 in the extracellular and 3.31 ± 0.09 in the lower leaflet of the ATP-unbound state, and 3.21 ± 0.08 and 3.85 ± 0.06 in the ATP-bound state. POPI is therefore enriched in both leaflets of both states, more strongly in the lower leaflet (paired P = 0.003 and P = 0.004), the leaflet on the side of the cytosolic domains, which carries phosphoinositides in macrophages; the ATP-bound state is higher than the ATP-unbound state in both leaflets (P = 3.9 × 10⁻⁴ extracellular; P = 0.001 cytosolic). DEI computed separately over the first and second halves of each trajectory shows that the cholesterol shell is converged and that the POPI shell was still filling during the first microseconds; the state ordering is the same in both halves. POPI makes up 29.0 ± 0.5% of the shell lipids in the ATP-unbound and 34.9 ± 0.5% in the ATP-bound state (Figure S5F). The ring is incomplete at 1 µs and closed by 10 µs in the cumulative maps of replica 1 (Figure 3H–M), consistent with the slow filling of the shell.

### POPI Contacts Are Dominated by Head-Group Interactions with Basic Residues

To separate electrostatic head-group contributions from acyl-chain packing, we decomposed POPI contacts into head-group and acyl-tail beads. Lys and Arg were enriched among the 50 residues with the most head-group contacts relative to their frequency across the protein (30% vs 10%, ATP-unbound; 42% vs 10%, ATP-bound; Fisher’s exact test, P < 0.001 for both), but absent from the top 50 tail-contacting residues in both states (0% vs 10%; P < 0.01). A few Lys and Arg residues contact acyl chains substantially, but none rank among the strongest tail contacts (Figure S6A,B).

Along the sequence, head-group contacts cluster at the TMD1 N-terminal segment and at TMD2 segments 1342–1345 and 1851–1879 in both states (Figure S6C,D). An additional cluster at the membrane-proximal face of NBD1 (Lys962, Arg965, Lys1029) appears mainly in the ATP-unbound state, consistent with its larger membrane-contact interface. The strongest head-group contacts are mostly Arg and Lys (Arg19, Arg20, Arg1342, Arg1344, Lys1345, and Arg1877 in both states), whereas the strongest tail contacts are aromatic and aliphatic (Phe1348 and Tyr841 rank first and second in both states; Figure S6E–H). These data suggest that POPI recruitment is driven mainly by head-group contacts with basic residues. These residue-level contacts are possible interactions that can be tested experimentally.

### ABCA1 Induces Local, State-Dependent Curvature Asymmetry

Curvature maps show localized hotspots of coupled negative and positive curvature confined to the vicinity of ABCA1 and asymmetric between leaflets (Figure 4A,B). Global curvature distributions remained centered at zero, indicating no large-scale bending (Figure 4C,D). Leaflets are named, and curvature is signed, by the side of the extracellular domains. Inter-leaflet asymmetry was negligible in magnitude in both states (|d| < 0.1), so the informative comparison is its consistency across replicas. In the ATP-unbound state, per-replica effect sizes were small and varied in sign (d = -0.017 to +0.010; Figure S7A–J). In the ATP-bound state, all five replicas had the same sign (d = −0.056 to −0.084, extracellular minus cytosolic leaflet; Figure S7K–T). Phosphate-bead representations illustrate the deformation near the transporter (Figure 4E,F). ABCA1 therefore acts as a local curvature modulator, with a weak but reproducible leaflet asymmetry associated with the ATP-bound state.

**Figure 4.**
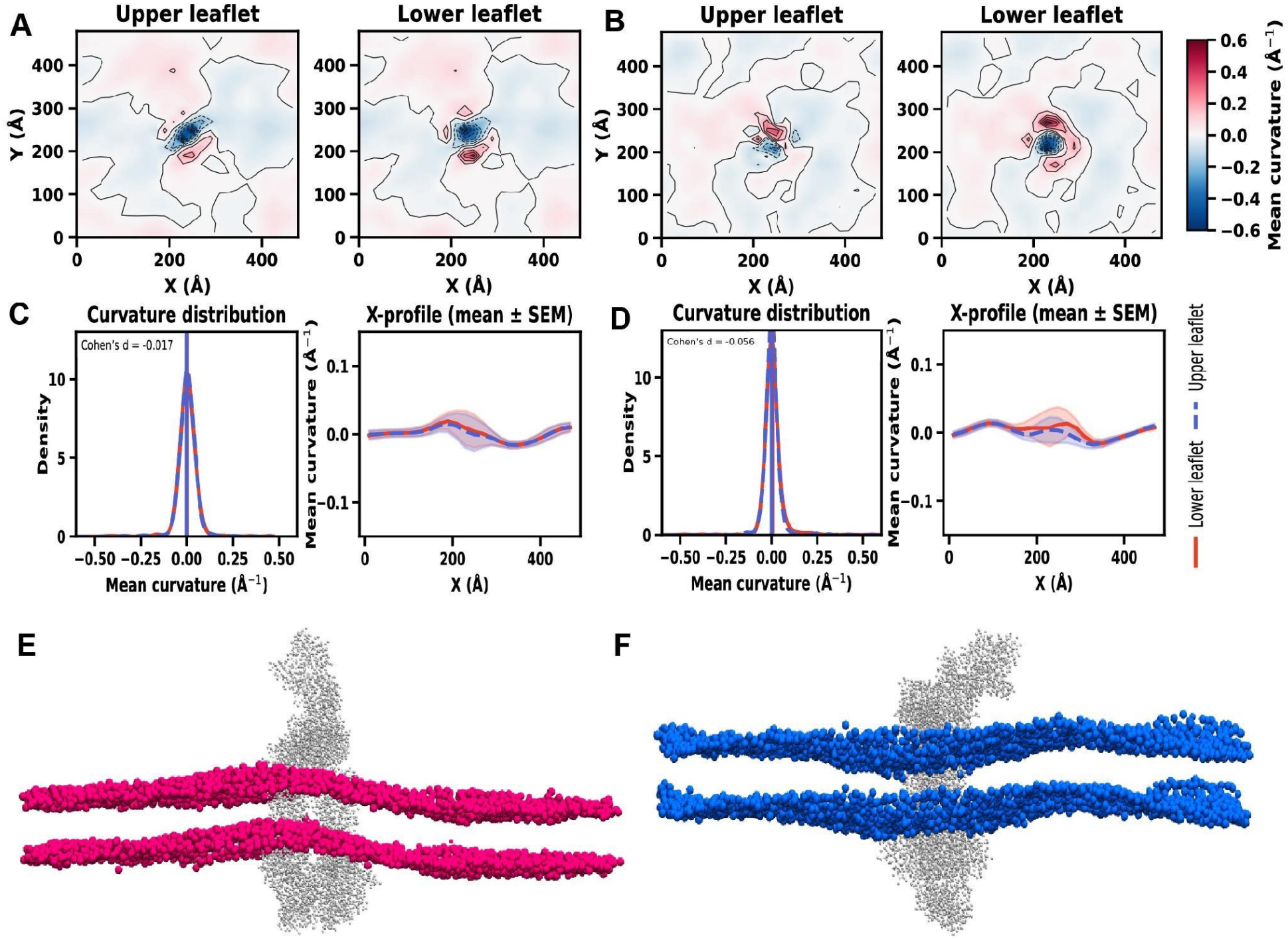
State-dependent membrane curvature near ABCA1. (A) Mean curvature maps (Å⁻¹) of the upper and lower leaflets for the ATP-unbound system. (B) The same for the ATP-bound system. (C) ATP-unbound state: leaflet curvature distributions (Cohen’s d = −0.017; left) and x-axis curvature profile (mean ± SEM; right). (D) The same for the ATP-bound state (Cohen’s d = −0.056). Curvature is signed relative to the extracellular direction, and d is extracellular minus cytosolic leaflet. (E, F) Three-dimensional views of bilayer deformation around ABCA1 in the ATP-unbound (E) and ATP-bound (F) states; beads are phospholipid phosphate groups. Panels show replica 1 of each state; all replicas are in Figure S7.

### Lipids Reach the ECD Gateway Only in the ATP-Unbound Ensemble

Segrest et al. identified a gateway at the base of the ECDs (residues 564–592) where phospholipids accumulate above the outer leaflet of a phosphatidylcholine bilayer.[14] We examined this region in all ten trajectories over 1–10 µs. In every ATP-unbound replica, lipids contacted the gateway in every analyzed frame (5.9 ± 0.7 lipids per frame), whereas no contact occurred in any ATP-bound replica (Figure S8A,B; Movie S1). Phospholipids were also drawn up out of the bilayer: 2.3 ± 0.6 phospholipids per frame lay at least 10 Å above the local membrane plane near the gateway, compared with 0.02 ± 0.01 in the ATP-bound state (P = 9 × 10⁻⁴; present in 80% versus 2% of frames; Figure S8C), and the height of the highest phosphate near the gateway averaged 11.9 ± 0.6 versus 2.1 ± 0.6 Å. The difference held with a 6 Å threshold (6.5 ± 1.1 versus 0.15 ± 0.03) and with a wider reference annulus (3.0 ± 0.6 versus 0.02 ± 0.01). The most frequent contacts were with residues 567–575, together with Arg579 and Glu584 (Figure S8D), a region that includes Lys568, whose substitution reduced lipid accumulation in earlier simulations and lipid efflux from cells.[14] Contacting lipids exchanged over the trajectories (55–92 different molecules per replica). POPI was enriched 3.7 ± 1.2-fold among them relative to its share of all lipids, whereas cholesterol was depleted (0.26 ± 0.26) (Figure S8E). The contact was already present after equilibration and persisted throughout production.

### Comparison with Experimental Data

We compared the simulations with the available experimental data (Table 1). Structural observables that differ between the states match the cryo-EM values, membrane properties fall within experimental ranges, and the lipid and interface observations are compatible with independent biochemical and cell-biological experiments. The structural rows of Table 1 verify that each ensemble samples its intended conformation; the biochemical and cell-biological comparisons are independent of the simulation inputs.

## Discussion

The two ABCA1 endpoint structures differ in a membrane in how often cholesterol flip-flops near the protein, in how long cholesterol stays in contact with the transmembrane domains, in the composition of the contact shell, in ECD tilt and ECD–TMD coupling, and in local membrane deformation. What the simulations add to the static structures is the membrane context: replicate-level statistics on the lipid environment of each state in the same macrophage-like bilayer (Figure 5).

**Figure 5.**
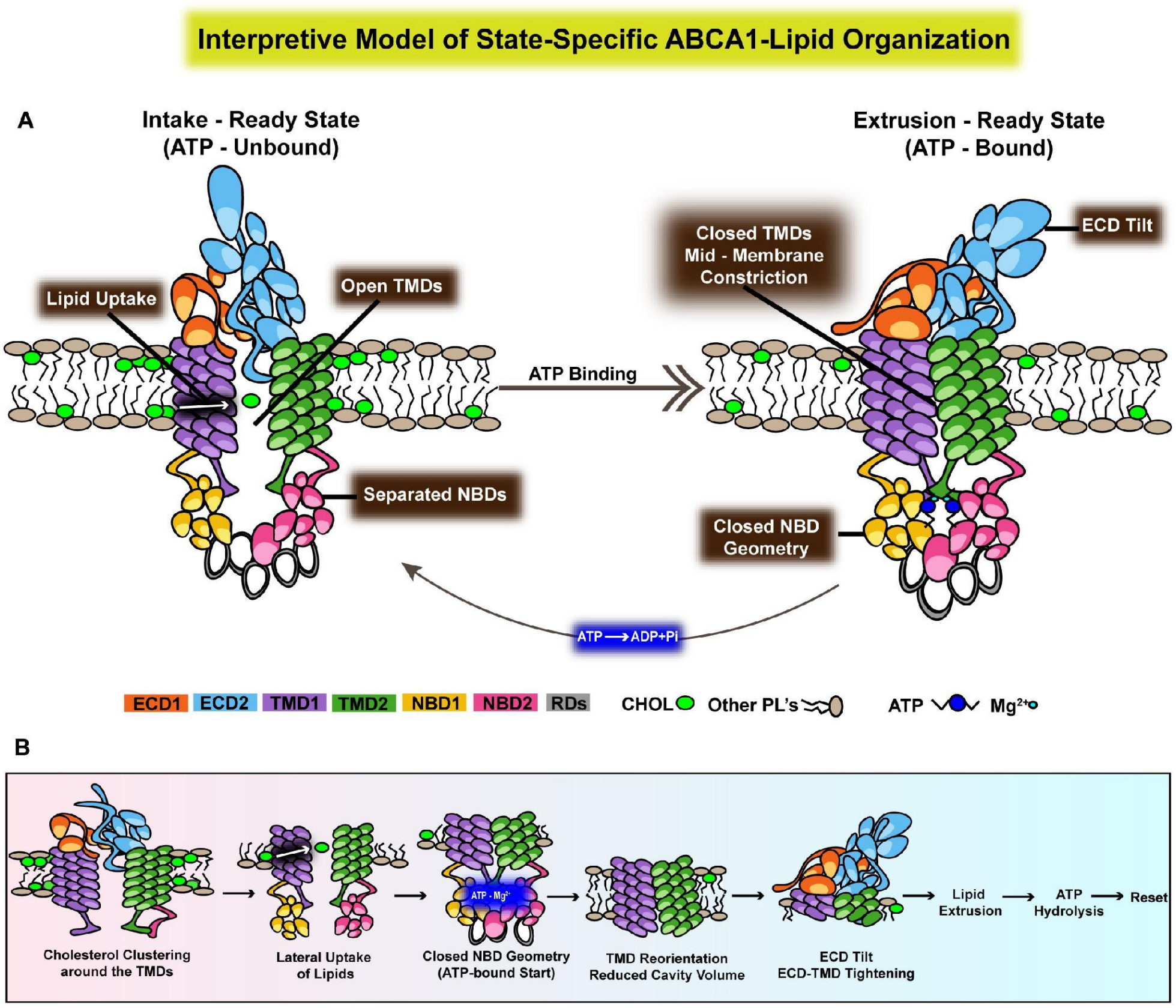
Interpretive summary of state-specific ABCA1–lipid organization. (A) Representative ATP-unbound (left) and ATP-bound (right) conformations in the membrane. The ATP-unbound state has separated NBDs and an open TMD arrangement compatible with lateral lipid entry; the ATP-bound state has closed NBDs, a rearrangement of the transmembrane helices, a mid-membrane cavity constriction, ECD tilting, and a tighter ECD–TMD interface. Domain colors: ECD1 orange, ECD2 teal, TMD1 purple-blue, TMD2 green, NBD1 yellow, NBD2 magenta, RDs gray. (B) Summary of features associated with each state. The ordering of steps is an interpretive model built from simulations of two fixed endpoint states, not an observed transition pathway; ATP hydrolysis and reset were not simulated.

Sun and Li described coordinated repositioning of TM1, TM2, TM7, and TM8 between the structures.[12] Our ensembles likewise show a state-dependent rearrangement of the transmembrane helices.

The tighter ECD–TMD interface of the ATP-bound state includes the Glu1645–Arg565 contact (7.2 versus 10.8 Å; residue 1645 is Glu in the UniProt sequence and is named Asp1645 by Sun and Li). The experimental finding that the R565A substitution reduces ABCA1-mediated cholesterol efflux[12] indicates that this interface involves a functionally important residue, consistent with a role for the ECD–TMD coupling seen in the simulations. Testing Glu1645 by mutagenesis would directly probe whether this specific contact contributes to function.

The longer cholesterol contact times at the lateral TMD grooves in the ATP-unbound state, and the absence of net cholesterol depletion from its protein shell relative to a protein-free membrane (control-normalized DEI 1.22 versus 0.91 in the ATP-bound state), are compatible with the lateral-access model proposed from the ATP-unbound structure.[10] The shorter, TMD2-localized contacts of the ATP-bound state are compatible with a post-intake landscape in which the compacted cavity limits sustained cholesterol contact. Cholesterol flip-flop near the protein depends on the state: in the contact shell it is 60% slower than in the bulk in the ATP-unbound state and 32% faster in the ATP-bound state, and the duration of the midplane passage does not differ between states. ABCA1 conformation therefore appears to affect how often flip-flop starts near the protein surface rather than how fast it proceeds. In the ATP-bound state the enhancement is confined to the first 0.6 nm, and the rate in the next shell is below the bulk value. These are rates of spontaneous flip-flop counted in both directions; net transfer between leaflets and efflux were not measured. CRAC/CARC motif residues are enriched among the contacts of flip-flopping cholesterol in the ATP-unbound state only, so sequence-specific cholesterol-recognition motifs do not explain where flip-flop occurs in both states. Whether this local modulation of cholesterol flip-flop contributes to efflux in cholesterol-loaded macrophages remains an open experimental question.

The ECD gateway distinguishes the two ensembles most sharply. Lipid contact and phospholipid lifting at residues 564–592 occurred in all five ATP-unbound replicas, whereas no ATP-bound replica showed contact. This agrees with the phospholipid accumulation reported for the 5XJY structure in a phosphatidylcholine membrane[14] and extends it to a multicomponent, cholesterol-containing bilayer, in which the contact was maintained over 10 µs in independent replicas and favored PI over cholesterol. The residues involved, including Lys568, overlap with positions where substitutions reduced lipid efflux from cells.[14] These observations suggest that phospholipids, rather than cholesterol, are what mainly occupy the gateway in the ATP-unbound conformation.

The PI-enriched shell is present in both states, and is stronger in the lower leaflet, on the side of the cytosolic domains, where phosphoinositides reside in macrophages. It is compatible with the high-capacity, lipid-mediated ApoA-I binding mode of ABCA1-expressing cells,[58] and with the experimental finding that ABCA1 translocates PI(4,5)P₂ to the outer leaflet, where it mediates ApoA-I binding and nascent HDL formation.[38] The contact decomposition suggests that head-group contacts with basic residues, rather than acyl-chain packing, drive this enrichment. If confirmed experimentally, a PI-rich environment maintained in both nucleotide states would mean ABCA1 keeps its surroundings primed for ApoA-I throughout its cycle. This hypothesis could be tested by mutating the basic head-group-contacting residues identified here (Arg19, Arg20, Arg1342, Arg1344, Lys1345, Arg1877) and measuring PI(4,5)P₂ exposure and ApoA-I binding.

These results suggest a few experiments: mutating the ATP-unbound cholesterol-contact residues (for example Ile691, Ser688, Leu15) and measuring cholesterol efflux; mutating gateway-contact residues (for example Lys570 and Trp574) and measuring phospholipid efflux; mutating Glu1645 to test the ECD–TMD contact; and mutating the basic POPI-contacting residues to test the PI-enriched shell.

### Limitations

Several limitations apply. The elastic network holds each state near its cryo-EM structure, so intermediates, transitions between the states, ATP hydrolysis and product release were not sampled. The two starting models were prepared by different routes (an earlier atomistic equilibration for 5XJY; MODELLER rebuilding of 342 of 2,270 residues, in 16 segments, for 7TBW), so a contribution of preparation to state differences cannot be excluded; this applies in particular to the gateway contact, which formed during equilibration and therefore cannot be assigned to nucleotide binding alone. Asp807, Pro813 and Val814 (in 5XJY) and Arg1877 (in both structures) lie in segments absent from the experimental coordinates, so results involving them are tentative. In addition, 5XJY superimposes with the minor of two conformations observed for ABCA1 in nanodiscs.[16] Absolute POPI enrichment depends on the Martini 2 phosphoinositide parameters, later revised in Martini 3;[32] comparisons between states and with the protein-free control are less affected. The bilayer is compositionally symmetric and contains no glycolipids, so transbilayer lipid asymmetry[37] is not modeled, and ApoA-I is not included.

## Conclusions

Five independent 10 µs replicas per state show that the ATP-unbound and ATP-bound structures of human ABCA1 present different lipid environments in a macrophage-like membrane. Cholesterol flip-flop at the protein surface is less frequent than in the bulk in the ATP-unbound state and more frequent in the ATP-bound state, and at the most persistently contacted residues the total contact time of a single cholesterol is about 1.8 times longer in the ATP-unbound state. Both states enrich phosphatidylinositol in the first lipid shell, mainly through head-group contacts with basic residues, and only the ATP-unbound ensemble shows lipid contact at the ECD gateway. These results yield testable predictions for cholesterol-contact, gateway, ECD–TMD and PI-contact residues, and the simulation inputs and analysis workflow are provided for reuse.

## Supporting information

ABCA1_Supplementary

## Data and Software Availability

All data needed to reproduce this work are deposited at Zenodo (https://doi.org/10.5281/zenodo.24304451) under a CC BY 4.0 (data) and MIT (code) license: starting structures (all-atom models and coarse-grained structures), complete topologies and force-field parameter files (Martini 2 protein, lipid, ion, ATP and Mg²⁺ parameters), index files, and machine-readable .mdp files for minimization, equilibration and production for both protein systems and the protein-free control; run input (.tpr) files; output trajectories reduced to protein and lipids at 100 ns intervals together with the final frame of every replica; the processed data behind every figure; and the analysis notebooks and scripts with their conda environment files. The software versions used are Python 3.6.15 with MDAnalysis 1.1.1, LiPyphilic 0.6.3, ProLint(py) 0.9.7, NumPy 1.19.5, SciPy 1.5.3 and pandas 1.1.5 for the flip-flop and contact analyses; Python 3.11 with MDAnalysis 2.11.0, LiPyphilic 0.12.1, ProDy 2.6.1, NumPy 2.4.6 and SciPy 1.17.1 for the structural, enrichment and membrane-property analyses; and Python 3.8 with MDAnalysis 2.0.0 and MembraneCurvature 0.0.2 for the curvature analysis (environment files in the deposit). A README in the deposit describes every file. All software used is freely available: GROMACS 2018.1, 2021.1, 2021.2 and 2022.3, martinize2/Vermouth 0.9.6, INSANE, MODELLER 10.4 (free academic license), MDAnalysis, LiPyphilic, ProLint, ProDy, CICLOP, MembraneCurvature, CG2AT2, SciPy, UCSF Chimera, UCSF ChimeraX, VMD, and PyMOL (open-source version).

## Supporting Information

Simulation parameters and replica start conditions with random seeds (Tables S1 and S2); the simulation system summary and per-leaflet lipid composition; protein and bilayer stability metrics; salt-bridge heatmaps, domain angle time series, and cholesterol-contact residues; replica-level cholesterol and POPI density maps with the protein-free control; cholesterol flip-flop, CRAC/CARC, intracavity cholesterol, and lipid-occupancy convergence analyses; POPI head-group and acyl-tail contact decomposition; replica-level membrane curvature analyses; lipid contact and lifting at the ECD gateway (Figures S1–S8); and notes on residue numbering, protonation states and charges, and analysis conventions (Notes S1–S3); and a movie of the ECD gateway in both states (Movie S1).

## Author Information

### Author Contributions

A.K.: conceptualization, data curation, formal analysis, investigation, methodology, software, visualization, writing (original draft, review and editing). S.S.: conceptualization, writing (review and editing). A.R.: conceptualization, funding acquisition, project administration, supervision.

### Notes

The authors declare no competing financial interest.

## Acknowledgments

The authors thank the Department of Computational Biology, the IIIT-Delhi HPC facility, and the IT Department at IIIT-Delhi for computational resources. This work was supported by the Science and Engineering Research Board (SERB), Government of India (SUR/2022/005466, A.R.); the Chanakya Doctoral Fellowship, iHub Anubhuti–IIITD Foundation (A.K.); Technology Innovation Hub iHub Anubhuti (IHUB Anubhuti/ProjectGrant/25, A.R.); and the Department of Biotechnology, Ministry of Science and Technology, Government of India (BT/PR45830/MED/12/963/2022, A.R.). Generative AI tools (Claude, Anthropic, including Claude Code; ChatGPT, OpenAI) were used during the preparation of this work (2025–2026) to edit and refine the text, to assist in writing and checking analysis scripts, and to assemble tables and figure panels from the processed data. The authors designed the study, verified all outputs, and take full responsibility for the content. All scripts are deposited at Zenodo.

## Abbreviations

ABC: ATP-binding cassette
ABCA1: ATP-binding cassette transporter A1
APL: area per lipid
ApoA-I: apolipoprotein A-I
CG: coarse-grained
CHOL: cholesterol
DEI: depletion–enrichment index
ECD: extracellular domain
HDL: high-density lipoprotein
LPC: lysophosphatidylcholine
NBD: nucleotide-binding domain
PI: phosphatidylinositol
POPC: 1-palmitoyl-2-oleoyl-sn-glycero-3-phosphocholine
POPE: 1-palmitoyl-2-oleoyl-sn-glycero-3-phosphoethanolamine
POPI: 1-palmitoyl-2-oleoyl-sn-glycero-3-phosphoinositol
POPS: 1-palmitoyl-2-oleoyl-sn-glycero-3-phosphoserine
POSM: palmitoyl-oleoyl sphingomyelin
RCT: reverse cholesterol transport
RD: regulatory domain
RMSD: root-mean-square deviation
RMSF: root-mean-square fluctuation
TMD: transmembrane domain.

## Notes

https://doi.org/10.5281/zenodo.24304451

### Competing Interest Statement

The authors have declared no competing interest.

