## Supplementary material for "Nucleotide-State-Dependent Cholesterol Retention and Flip-Flop around Human ABCA1 in Coarse-Grained Simulations": ABCA1_Supplementary: ABCA1_supplementary.pdf

*Corresponding author: arjun@iiitd.ac.in


Number of figures: 8 · Number of tables: 2 · Number of movies: 1

#### Contents



| Item | Content |
| --- | --- |
| Table S1 | Simulation parameters for minimization, equilibration, and production |
| Table S2 | Replica start conditions and random seeds |
| Figure S1 | ABCA1 domain organization, simulation dataset, and per-leaflet lipid composition |
| Figure S2 | Protein stability and bilayer equilibrium properties |
| Figure S3 | Salt-bridge networks, domain angles, and cholesterol-contact residues |
| Figure S4 | Replica-level cholesterol and POPI density maps and protein-free control |
| Figure S5 | Cholesterol flip-flop, CRAC/CARC analysis, raw occupancy, and occupancy convergence |

| Item | Content |
| --- | --- |
| Figure S6 | POPI head-group versus acyl-tail contact decomposition |
| Figure S7 | Replica-level membrane curvature |
| Figure S8 | Lipid contact and lifting at the ECD gateway |
| Movie S1 | The ECD gateway in the ATP-unbound and ATP-bound states |
| Notes S1–S3 | Residue numbering and tags; protonation and charges; analysis conventions |

#### Simulation Parameters

**Table S1. Simulation Parameters.** All .mdp files are deposited at Zenodo (https://doi.org/10.5281/zenodo.24304451).

| Parameter | Minimization | Equilibration | Production |
| --- | --- | --- | --- |
| Algorithm / integrator | Steepest descent, up to 150,000 steps | Leap-frog (md) | Leap-frog (md) |
| Time step | — | 20 fs | 20 fs |
| Length | — | 3 ns (150,000 steps) | 10 μs × 5 replicas per state; 10 μs control |
| Ensemble | — | — | NPT |
| Velocity generation | — | gen_vel = yes, 300 K, gen_seed = −1 | gen_vel = yes, gen_seed = −1 (seeds in Table S2) |
| Thermostat, T, τT | — | V-rescale, 300 K, 1 ps | V-rescale, 300 K, 1 ps |

| **Parameter** | **Minimization** | **Equilibration** | **Production** |
| --- | --- | --- | --- |
| Temperature-coupling groups | — | Protein, lipid, W, NA (+ ION, ATP in ATP-bound) | Protein, lipid, W, NA (+ ION, ATP in ATP-bound) |
| Barostat, P, $\tau P$, compressibility | — | Berendsen, semi-isotropic, 1 bar, 4 ps, $4.5 \times 10^{-5}$ $bar^{-1}$ | Parrinello–Rahman, semi-isotropic, 1 bar, 12 ps, $3 \times 10^{-4}$ $bar^{-1}$ |
| Cutoff scheme | Verlet, nstlist 20, buffer tolerance 0.005 | Verlet, nstlist 20, buffer tolerance 0.005 | Verlet, nstlist 20, buffer tolerance 0.005 |
| Van der Waals | Cutoff 1.1 nm, potential-shift-verlet | Cutoff 1.1 nm, potential-shift-verlet | Cutoff 1.1 nm, potential-shift-verlet |
| Electrostatics | Reaction-field, 1.1 nm, $\varepsilon r = 15$, $\varepsilon rf = 0$ | Reaction-field, 1.1 nm, $\varepsilon r = 15$, $\varepsilon rf = 0$ | Reaction-field, 1.1 nm, $\varepsilon r = 15$, $\varepsilon rf = 0$ |
| Constraints | Flexible (-DFLEXIBLE) | GROMACS default (LINCS, order 4, 1 iteration) | GROMACS default (LINCS, order 4, 1 iteration) |
| Position restraints | None | None | None |
| Output frequency | — | 20 ps (xtc) | 20 ps (xtc, precision 0.01 nm); PBC-corrected protein + lipid trajectories saved every 1 ns for analysis |
| Software | GROMACS 2018.1 (ATP-unbound); 2021.1 (ATP-bound, control) | GROMACS 2021.1 | GROMACS 2021.1, 2021.2 and 2022.3 (per run: unbound rep1 2021.2, rep2 2022.3, rep3 2022.3, rep4 2021.2, rep5 2021.1; bound rep1 2021.1 then 2022.3, rep2 2021.1, rep3 2022.3, rep4 2022.3, rep5 2021.2; control 2021.1) |

**Table S2. Replica Start Conditions and Random Seeds.**

| System | Replica | Starting coordinates | Seeds (gen_seed = −1, not recorded; thermostat Id-seed) | Length |
| --- | --- | --- | --- | --- |
| ATP-unbound (5XJY) | 1 | Shared equilibrated structure | Id-seed -109609987 | 10 µs |
| ATP-unbound (5XJY) | 2 | Shared equilibrated structure | Id-seed -302262025 | 10 µs |
| ATP-unbound (5XJY) | 3 | Shared equilibrated structure | Id-seed -620765747 | 10 µs |
| ATP-unbound (5XJY) | 4 | Shared equilibrated structure | Id-seed -1107558485 | 10 µs |
| ATP-unbound (5XJY) | 5 | Shared equilibrated structure | Id-seed -3155998 | 10 µs |
| ATP-bound (7TBW) | 1 | Shared equilibrated structure | Id-seed 801079227 | 10 µs |
| ATP-bound (7TBW) | 2 | Shared equilibrated structure | Id-seed -319818442 | 10 µs |
| ATP-bound (7TBW) | 3 | Shared equilibrated structure | Id-seed -537538689 | 10 µs |
| ATP-bound (7TBW) | 4 | Shared equilibrated structure | Id-seed -1091600841 | 10 µs |

| System | Replica | Starting coordinates | Seeds (gen_seed = −1, not recorded; thermostat ld-seed) | Length |
| --- | --- | --- | --- | --- |
| ATP-bound (7TBW) | 5 | Shared equilibrated structure | ld-seed -96869545 | 10 µs |
| Protein-free control | 1 | Own equilibrated structure | ld-seed 2005923819 | 10 µs |

All five replicas of a state start from the same equilibrated coordinates (identical in the run input files) and differ in their initial velocities (random seed not recorded) and thermostat seeds. Equilibration ld-seeds: ATP-unbound -1077941272, ATP-bound -1628441347, control -1476527234. The ATP-unbound replica 1 and 4 trajectories were extended from shorter run input files to 10 µs with the same seed.

### Supporting Figures

**A**

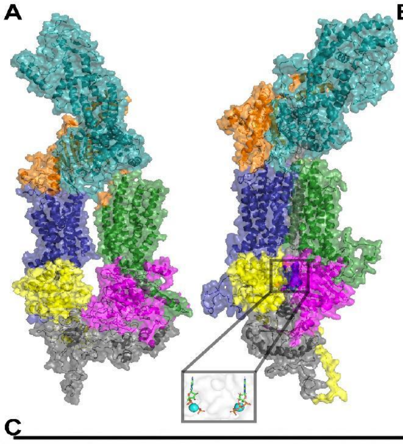

**B**

| Parameter | ATP-unbound ABCA1 (n = 5) | ATP-bound ABCA1 (n = 5) | Lipid-only control (n = 1) |
| --- | --- | --- | --- |
| Simulation time (each) | 10 μs | 10 μs | 10 μs |
| Total simulation time | 50 μs | 50 μs | 10 μs |
| PDB structure | 5XJY | 7TBW | – |
| Box dimensions (x, y, z) | 478 × 478 × 256 Å | 478 × 478 × 256 Å | 473 × 473 × 77 Å |
| Cofactors | None | ATP, $Mg^{2+}$ | None |
| Total lipid molecules | 8,338 | 8,342 | 8,448 |
| Water (W beads) | 413,693 | 412,935 | 65,117 |
| Ion species | $Na^+$ | $Na^+$, $Mg^{2+}$ | $Na^+$ |
| Total ion count | 1,522 | 1,522 | 1,520 |

**C**

| Lipid species | Description | Upper leaflet count (n) | Lower leaflet count (n) | Total count (n) | Mole % (of total) |
| --- | --- | --- | --- | --- | --- |
| POPC | Phosphatidylcholine | 1,500 | 1,503 | 3,003 | 36.0 |
| POSM | Sphingomyelin | 500 | 501 | 1,001 | 12.0 |
| LPC | Lyso-phosphatidylcholine | 208 | 208 | 416 | 5.0 |
| POPE | Phosphatidylethanolamine | 500 | 501 | 1,001 | 12.0 |
| POPS | Phosphatidylserine | 333 | 334 | 667 | 8.0 |
| POPI | Phosphatidylinositol | 416 | 417 | 833 | 10.0 |
| CHOL | Cholesterol | 708 | 709 | 1,417 | 17.0 |
| Total | – | 4,165 | 4,173 | 8,338 | 100 |

**Figure S1. Structural organization of ABCA1 and overview of the simulation systems.** (A) ABCA1 in two orientations. ECD1 (orange) and ECD2 (teal) form the extracellular tunnel; TMD1 (purple-blue) and TMD2 (green) span the bilayer; NBD1 (yellow) and NBD2 (magenta) bind and hydrolyze ATP; RDs are gray. ATP is shown as ball-and-stick and $Mg^{2+}$ as spheres. (B) The coarse-grained dataset: five ATP-unbound (PDB 5XJY) and five ATP-bound (PDB 7TBW) systems and one protein-free control, each simulated for 10 μs (110 μs in total). Protein systems were built in a 50 × 50 × 25 $nm^3$ box that measured 47.88 × 47.88 × 25.65 $nm^3$ (ATP-unbound) and 47.89 × 47.89 × 25.60 $nm^3$ (ATP-bound) after equilibration and the control 47.3 × 47.3 × 7.7 $nm^3$. The ATP-unbound reference system contained 513,350 beads: one ABCA1 chain (2,261 canonical residues plus 44 expression-tag residues), 8,338 lipids, 413,693 water beads, and 1,522 $Na^+$ ions. (C) Per-leaflet lipid composition of the ATP-unbound reference system as built (upper, lower, and total counts and mole percentage of POPC, POSM, LPC, POPE, POPS, POPI, and cholesterol); 4,165 lipids in the upper and 4,173 in the lower leaflet. Cholesterol exchanges between the leaflets during the runs.

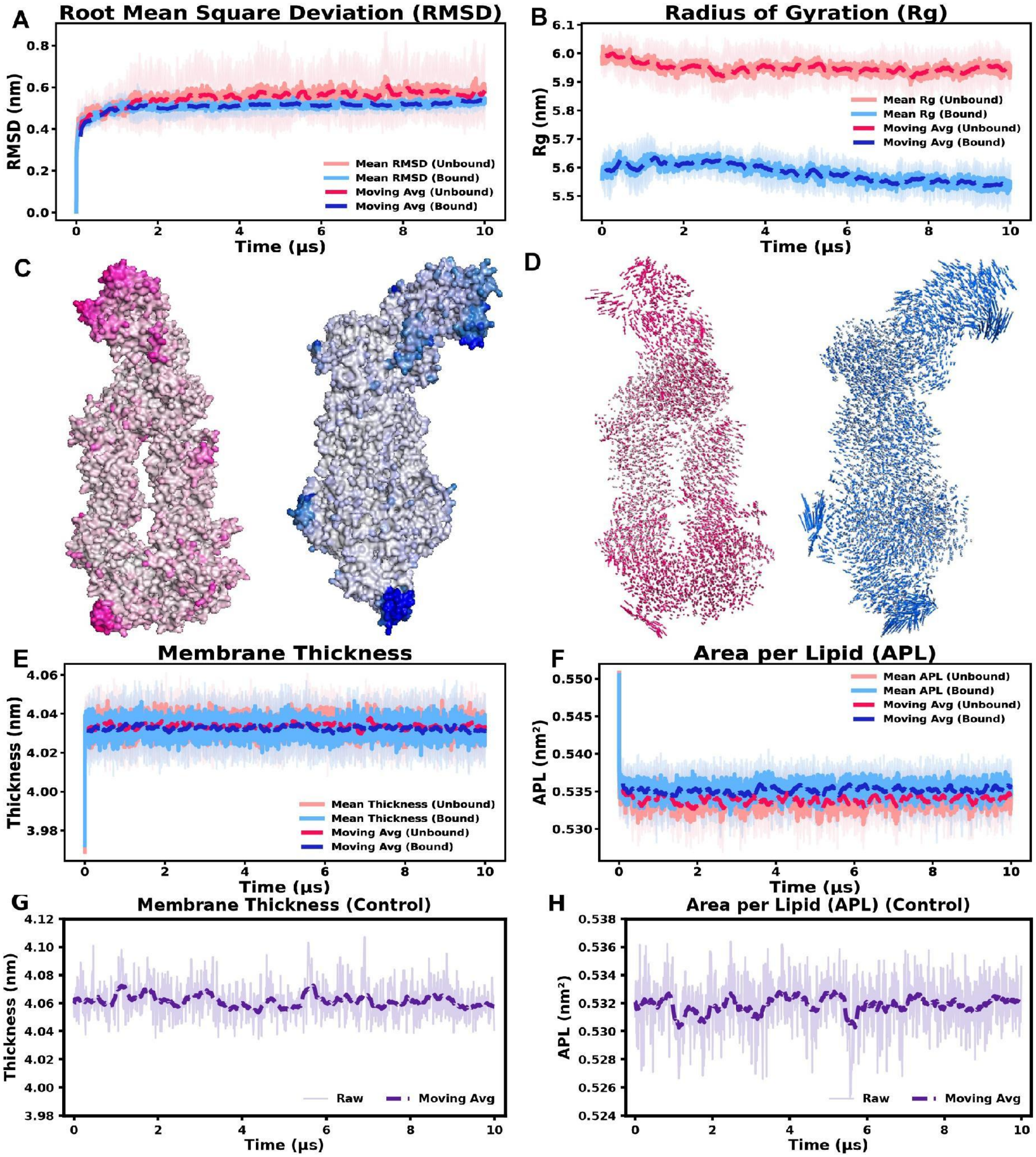


**Figure S2. Protein stability and bilayer equilibrium properties.** (A) Protein RMSD over time in the ATP-unbound and ATP-bound states; dashed line, mean; shading, range across replicas. Plateaus (second half, 2,261 canonical residues) are 0.57 ± 0.11 nm (ATP-unbound) and 0.52 ± 0.02 nm (ATP-bound). (B) Radius of gyration over time (5.92 ± 0.04 nm ATP-unbound; 5.54 ± 0.02 nm ATP-bound). (C) Residue-wise B-factors ($B = 8\pi^2\langle u^2 \rangle$) mapped onto representative structures, ATP-unbound (left, pink) and ATP-bound (right, blue); the ECD1 extremities and NBDs are most flexible. (D) Porcupine plots of the first principal component for each state. (E)

Thickness of the protein-containing bilayers (~4.0 nm). (F) Area per lipid of the protein-containing bilayers (0.531 $nm^2$ for lipids more than 3 nm from the protein; 0.535 $nm^2$ for all lipids, which includes the protein footprint). (G) Thickness of the protein-free control bilayer, measured as the leaflet separation in local cells (mean 4.06 nm; the same measure gives 4.06 nm for the protein-containing bilayers, whose values in E are from MembThickness). (H) Area per lipid of the control bilayer. In G and H, faint traces are per-frame values and bold dashed lines are moving averages from the single control simulation. All panels were computed for the 2,261 canonical residues with Martini bead masses; in C the beads of replicate 1 are drawn as spheres and in D the first principal component as arrows, viewed along y with the extracellular domains at the top.

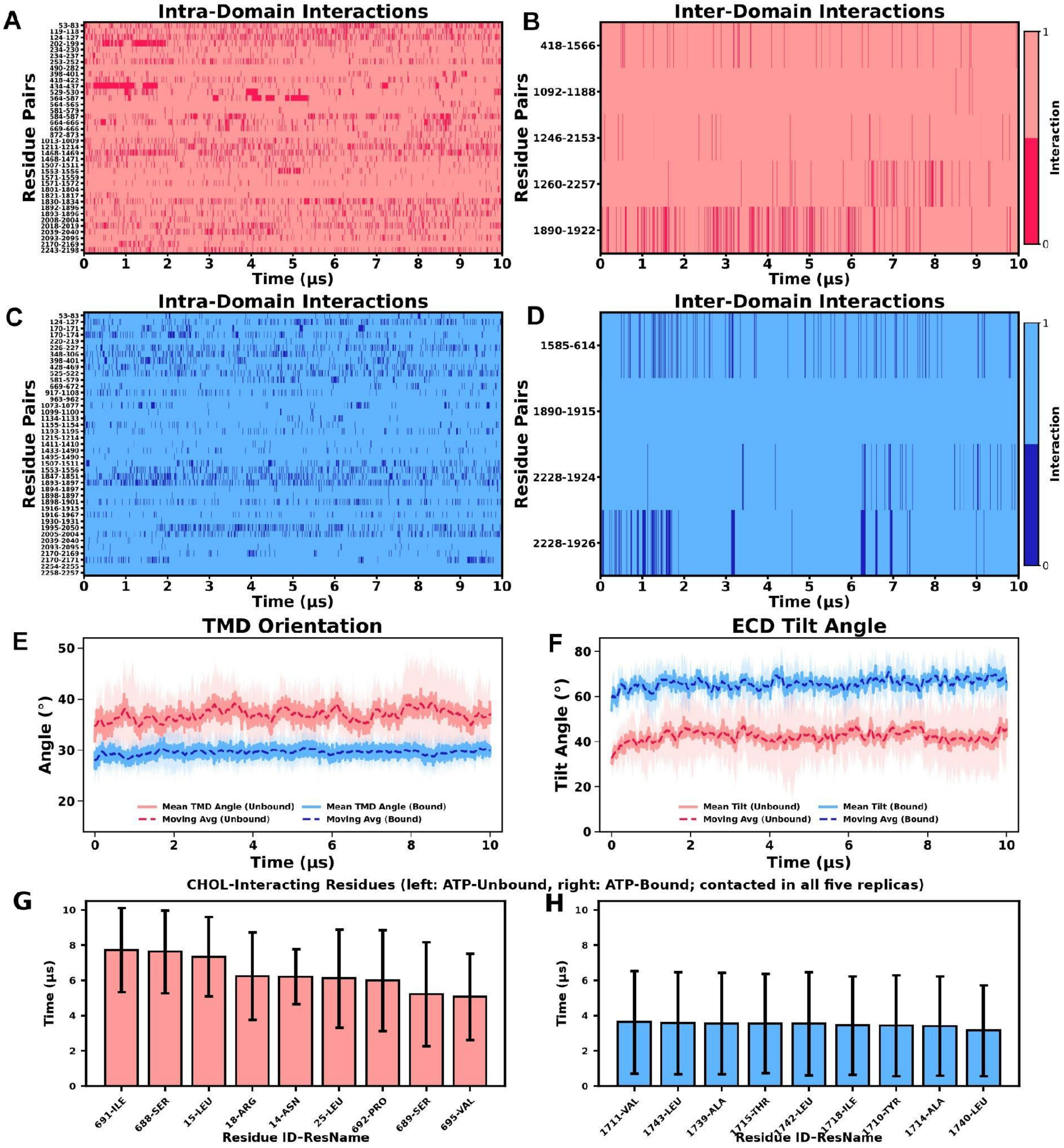


**Figure S3. Salt-bridge networks, domain orientation, and cholesterol contacts.** (A, B) Time-resolved intra-domain (A) and inter-domain (B) salt bridges of replicate 1 in the ATP-unbound state (residue centers of mass within 0.6 nm; pairs with ≥70% occupancy in all five replicas; light, present; dark, absent). (C, D) The same for the ATP-bound state. (E) Angle between the axes of the TM5/TM6 and TM11/TM12 helix pairs over time (~37° ATP-unbound; ~30° ATP-bound; mean ± SD of five replicas shaded). (F) ECD tilt relative to the membrane normal over time (~66° ATP-bound versus ~42° ATP-unbound in the replicate means; peaks 66° and 37°; $P = 0.005$). (G) Residues with the longest cholesterol contacts in the ATP-unbound state (≤0.6 nm; ≥5 μs). (H) The same for the ATP-bound state (≤0.6 nm; ≥2.5 μs). In G and H, bars are mean ± SD over five replicas; only residues meeting the criterion in all five replicas are shown. Salt bridges involving the RDs are shown for completeness but not interpreted, because the RDs of 5XJY are assigned in swapped positions.

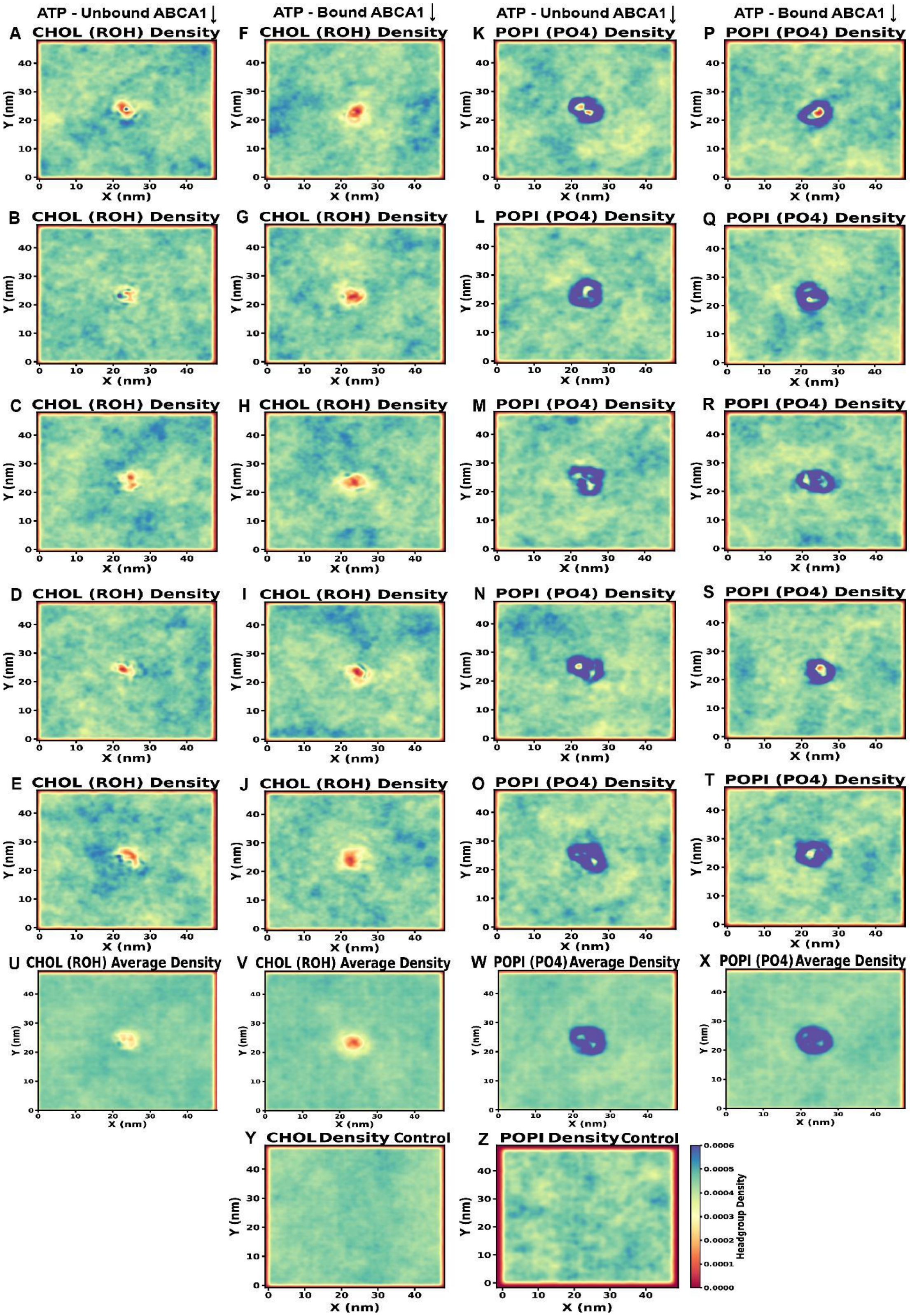



**Figure S4. Replica-level reproducibility of cholesterol and POPI organization.** All maps show normalized lipid density (probability per $nm^2$; color scale $0–6 \times 10^{-4}$ $nm^{-2}$). Maps are plotted in simulation-box coordinates; the ATP-bound system is oriented with its ECDs toward $-z$, so its maps are viewed from the cytosolic side. (A–E) Upper-leaflet cholesterol (ROH bead) density for ATP-unbound replicas 1–5. (F–J) The same for ATP-bound replicas 1–5. (K–O) POPI (PO4 bead) density of both leaflets for ATP-unbound replicas 1–5, showing the protein-proximal PI-rich ring. (P–T) The same for ATP-bound replicas 1–5. (U, V) Ensemble-averaged cholesterol density, ATP-unbound (U) and ATP-bound (V). (W, X) Ensemble-averaged POPI density, ATP-unbound (W) and ATP-bound (X). (Y, Z) Cholesterol (Y) and POPI (Z) density in the protein-free control (mean of the two leaflets), which shows neither feature.

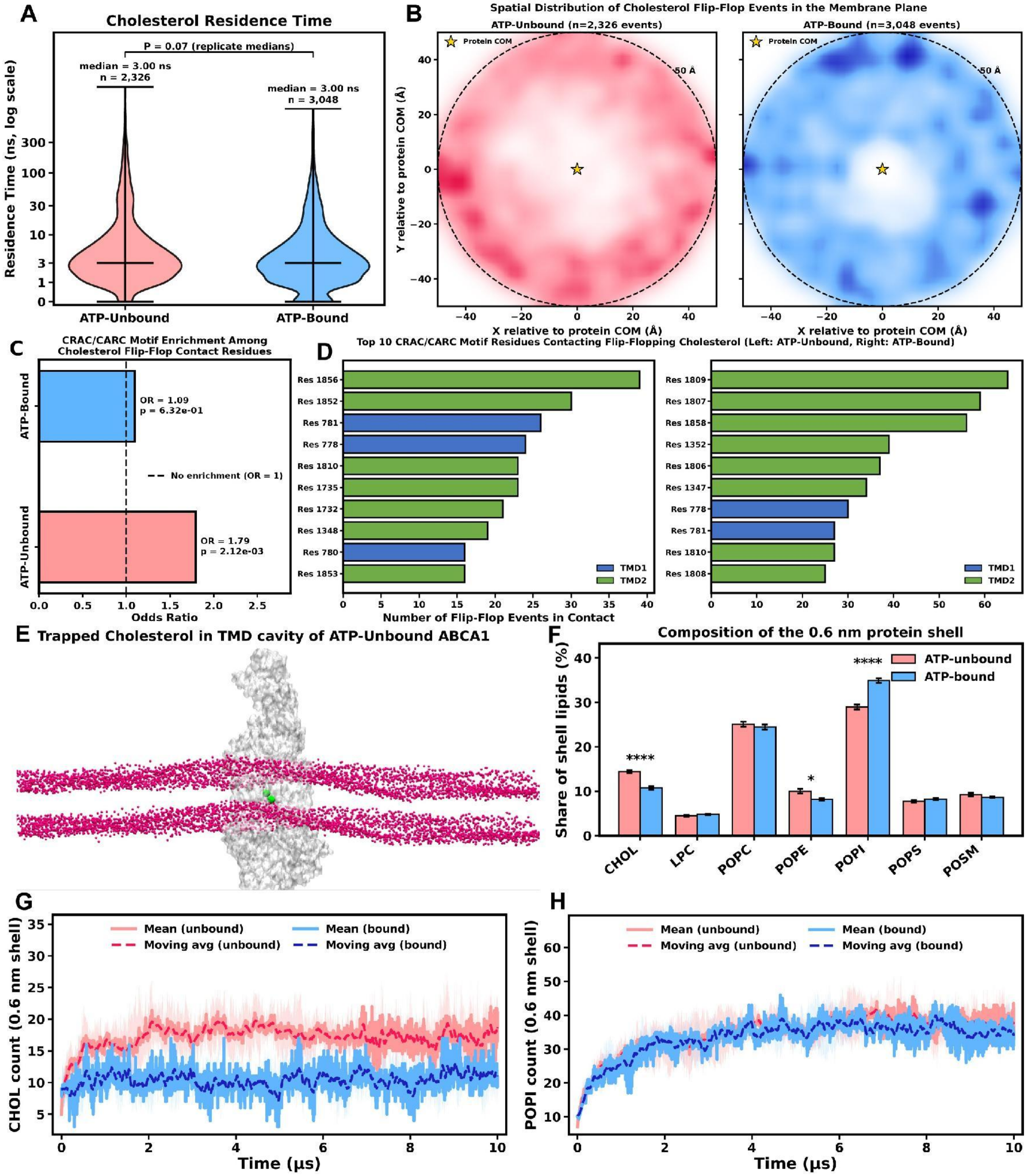


**Figure S5. Cholesterol flip-flop, CRAC/CARC analysis, intracavity cholesterol, and lipid-occupancy convergence.** (A) Longest contiguous midplane residence during successful near-protein flip-flop events (log-scale violin; $n = 2326$ ATP-unbound and 3048 ATP-bound events; pooled median 3 ns in both states; replicate medians 3–4 ns and 3 ns, $P = 0.07$). (B) 2D density of near-protein flip-flop locations relative to the protein center of mass (star); dashed circle, 50 Å radius. (C) Enrichment of CRAC/CARC residues among the residues contacted by flip-flopping cholesterol, as an odds ratio against the residues of the transmembrane domains (two-tailed Fisher's exact test); ATP-unbound, $OR = 1.79$, $P = 0.002$; ATP-bound, $OR = 1.09$, $P = 0.63$; dashed line, $OR = 1$. (D) The ten CRAC/CARC residues most often contacted by flip-flopping cholesterol in each state, colored by domain (TMD1 blue, TMD2 green); note different x-axis scales. (E) Snapshot of a cholesterol molecule (green) at the midplane within the TMD cavity of ATP-unbound ABCA1. (F) Composition of the 0.6 nm protein shell: share of each lipid species among the lipids with a bead within 0.6 nm of the protein (mean ± SEM, $n = 5$ replicas; Welch's t-test, $*P < 0.05$, $****P < 0.0001$). (G, H) Number of cholesterol (G) and POPI (H) molecules within 0.6 nm of the protein over 10 µs; line, mean and moving average; shading, SD across five replicas. The POPI shell fills during the first microseconds and then plateaus; the ordering of the states is the same in both halves of the trajectories.

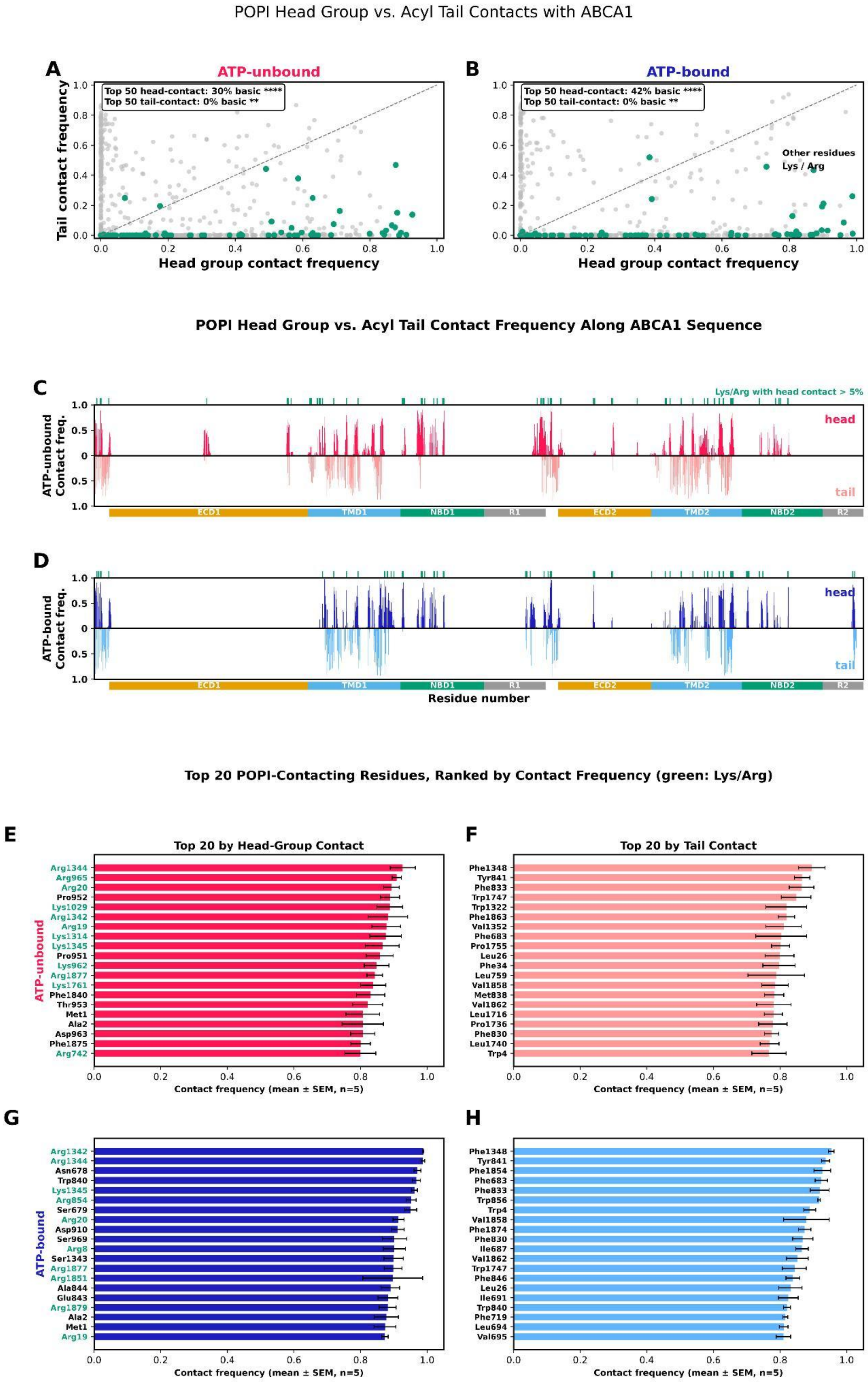



**Figure S6. Decomposition of POPI contacts into head-group and acyl-tail components.** (A, B) Head-group versus acyl-tail contact frequency per residue in the ATP-unbound (A) and

ATP-bound (B) states, with basic residues (Lys, Arg) highlighted; insets give the percentage of Lys and Arg among the top 50 head-group and tail-contacting residues (Fisher's exact test). (C, D) Head-group (upper) and acyl-tail (lower) contact frequency along the sequence, ATP-unbound (C) and ATP-bound (D), with domain boundaries below and head-group-contacting basic residues (frequency $> 5\%$) marked above. (E–H) The 20 residues with the highest POPI contact frequency (mean ± SEM, $n = 5$): head group, ATP-unbound (E) and ATP-bound (G); acyl tail, ATP-unbound (F) and ATP-bound (H). At coarse-grained resolution these are candidate interactions.

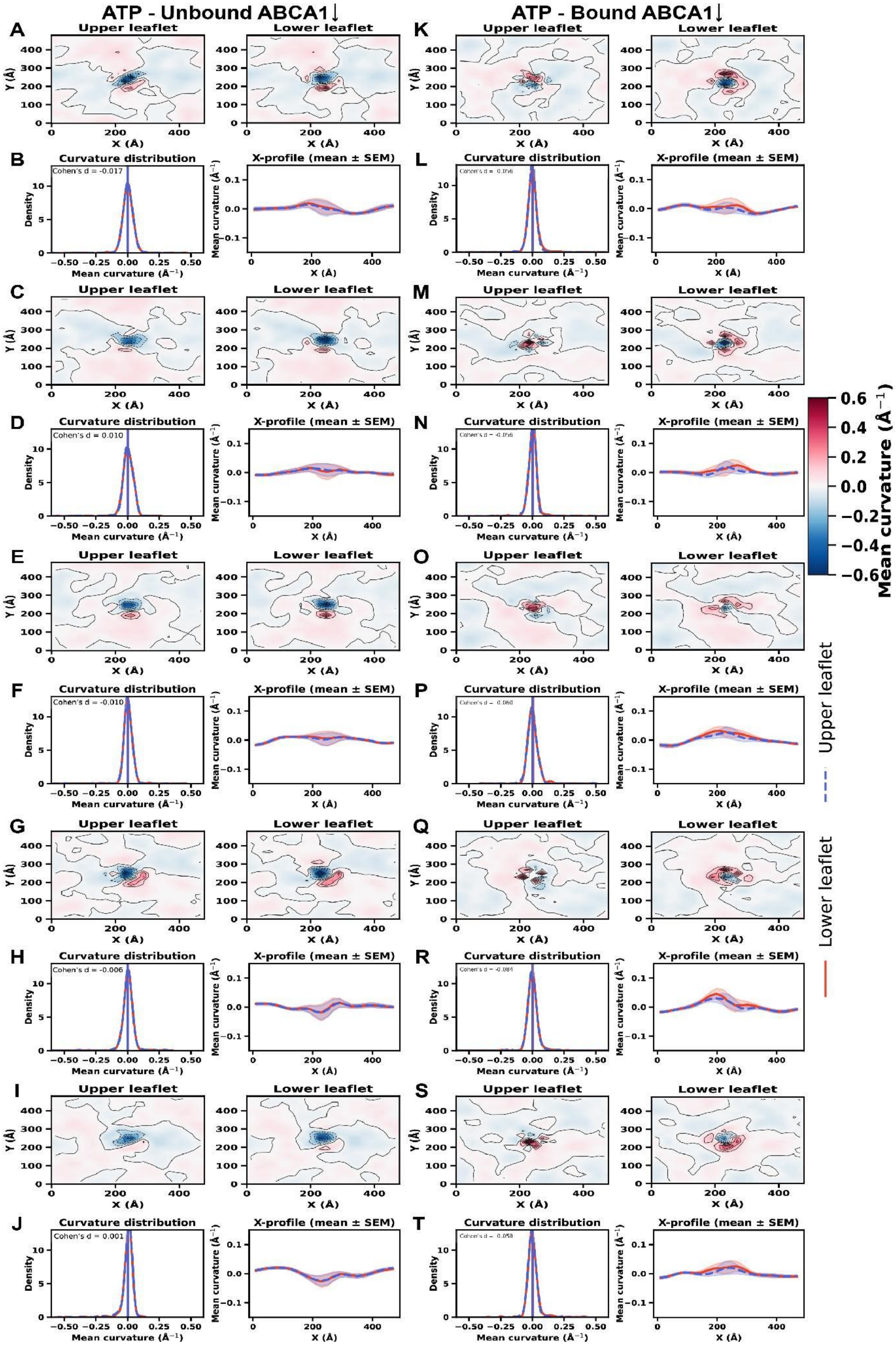


**Figure S7. Replica-level membrane curvature.** (A–J) Mean curvature of the upper and lower leaflets for ATP-unbound replicas 1–5 (top to bottom); for each replica, 2D curvature map (left), leaflet curvature distributions with Cohen's d (middle), and x-axis curvature profile, mean ± SEM (right). (K–T) The same for ATP-bound replicas 1–5. Global distributions are centered at zero in all replicas. ATP-unbound d values vary in sign (-0.017 to +0.010); all ATP-bound values share the same sign (-0.056 to -0.084). Leaflets are named, and curvature is signed, by the side of the extracellular domains; d = upper (extracellular) − lower (cytosolic).

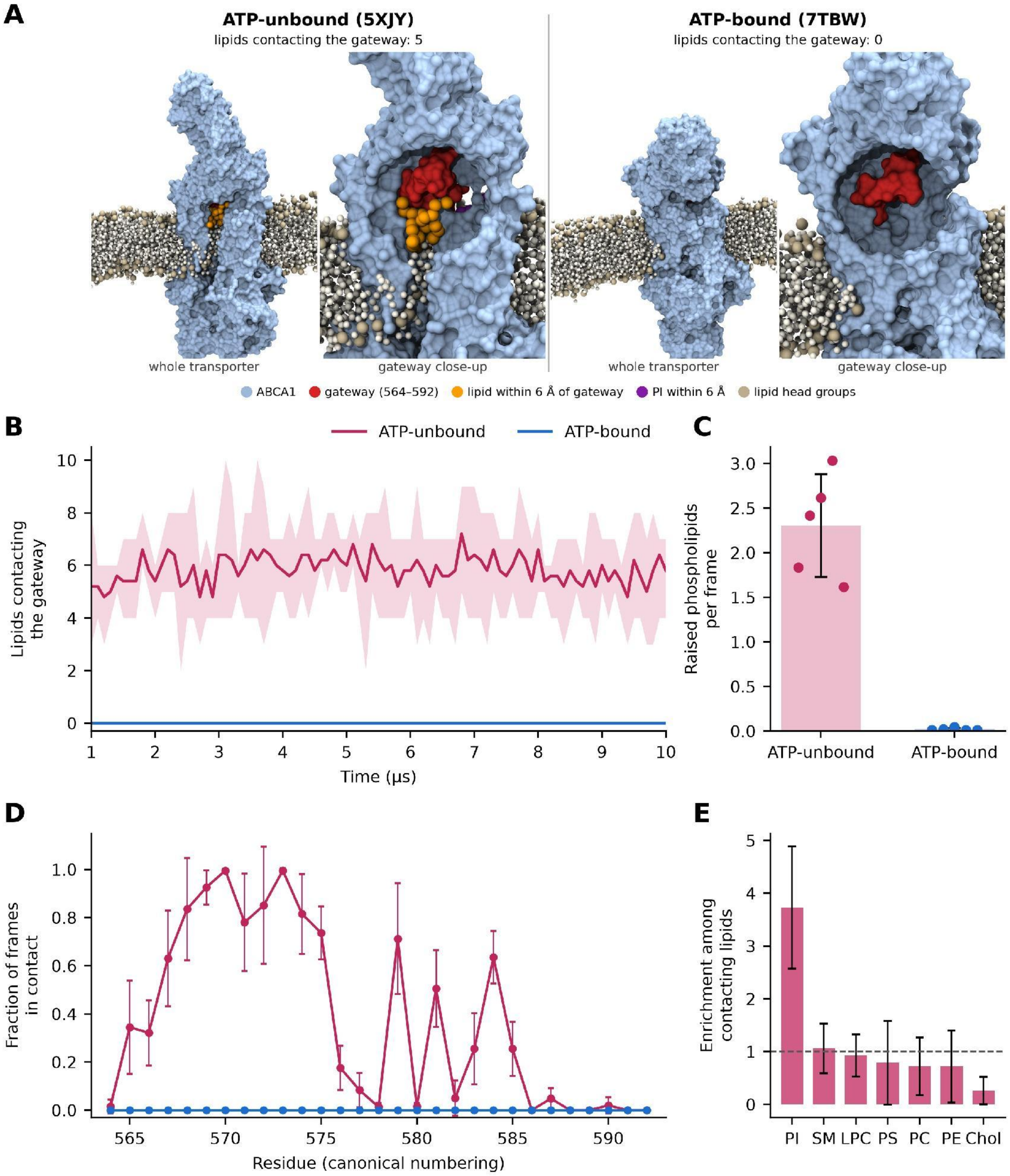


**Figure S8. Lipids at the ECD gateway (residues 564–592).** (A) Replica 1 of the ATP-unbound (left) and ATP-bound (right) states at 5 μs, showing the whole transporter and a close-up of the gateway in which the part of the protein in front of the gateway is not drawn (Movie S1); gateway residues red, lipids within 6 Å of the gateway orange (PI purple), membrane shown as a 40 Å slab with the extracellular side up. (B) Number of lipids contacting the gateway from 1 to 10 μs (mean of five replicas; shading, range). (C) Phospholipids at least 10 Å above the local membrane plane per frame (points, replicas; bars, mean ± SD; $P = 9 \times 10^{-4}$, Welch's t-test). (D) Fraction of frames in which each gateway residue contacted a lipid (mean ± SD across replicas). (E) Enrichment of each lipid species among the lipids contacting the gateway in the ATP-unbound state, relative to its share of all lipids (mean ± SD; dashed line, 1); the ATP-bound state had no contacts.

**Movie S1.** The ECD gateway in replica 1 of the ATP-unbound (left) and ATP-bound (right) states over 10 µs, one frame every 25 ns, shown as in the close-up of Figure S8A.

#### Supplementary Notes

**Note S1. Residue numbering and expression tags.** The ATP-unbound model has 2,305 residues: the 2,261 canonical residues (UniProt O95477), 21 N-terminal tag residues (MADYKDDDDKSGPDEVDASGR) and 23 C-terminal tag residues (LEGSDEVDAVEGSHHHHHHHHHH, which contains a His10 tag). Its residue numbers are the canonical numbers plus 21. The ATP-bound model has 2,270 residues: the 2,261 canonical residues followed by a FLAG peptide (GDYKDDDDK); its numbers are canonical. All 2,261 canonical positions are identical to UniProt O95477 in both models. Spot checks (the residue at random positions, with its neighbours in UniProt) are in Methods_residue_numbering_random_check.csv of the deposit. Of the 2,270 residues of the ATP-bound model, 342 (about 15%, in 16 segments listed in Methods_7TBW_modelled_segments.csv of the deposit) were absent from the 7TBW coordinates and rebuilt with MODELLER.

**Note S2. Protonation states and charges.** Martini 2.2 histidine is a neutral residue (backbone bead P5; side-chain beads SC4, SP1, SP1; charges zero); the labels HSD (ATP-unbound) and HSE (ATP-bound) in the topologies do not change the coarse-grained model. The canonical sequence has 40 histidines; the ATP-unbound model has 10 more in its C-terminal tag. Net charge of the protein: −22 (ATP-unbound; canonical −12, tags −5 and −5) and −15 (ATP-bound; canonical −12, FLAG −3); N-terminal backbone bead +1, C-terminal backbone bead −1; ATP −4 each.

**Note S3. Analysis conventions.** All distances, angles and contacts of the protein use the 2,261 canonical residues. Centers of mass, mass-weighted fits and principal axes use the masses of the Martini topology: 72 u for regular beads and 45 u for the small beads of ring-containing side chains (Phe, Tyr, Trp, His). The coarse-grained pdb files carry no masses, so they were taken from the topology stored in the run input files.
